# Multiplexable synthetic urinary biomarkers for in vivo intracellular monitoring

**DOI:** 10.64898/2026.12.03.771170

**Authors:** Connor C. Call, Michelle Shen, Meng Zhang, Renzhi Yang, Kairui Bi, Unyime M. Effiong, Dawiyat Massoudi, Lea Lemaitre, Renumathy Dhanasekaran, Yin Liu, Nirao M. Shah, Xiaojing J. Gao

## Abstract

Urine offers a noninvasive window into preclinical models and patients, yet it has limited access to intracellular events. We designed PHAROS (Proteins Harnessed for Renal Output Sampling), a suite of genetically encoded protein reporters that efficiently filter into and can be detected in the urine. We leveraged orthogonal pull-down tags and proteolytic cleavage sites to multiplex PHAROS. We demonstrated PHAROS signals originated from the liver, lung, and brain, used it for multiplex *in vivo* screening, and created a genetic reporter for noninvasive detection of metastatic colorectal cancer in a murine model. PHAROS’s broad compatibility with delivery modalities and molecular cellular contexts provides a new platform for monitoring living organisms through noninvasive liquid biopsy.

## Introduction

Urine testing offers a simple and noninvasive method for probing health status, such as tests for key metabolites indicative of disease or infection. However, the clinical information that can be gained from natural urinary biomarkers is extremely limited, mostly involving general metabolites^1,2^, protein content indicative of heart or kidney malfunction^1,3^, infectious agents^4^, or particular hormones^5^. In contrast, blood testing reveals information about much richer biomarkers^6,7^; yet the invasive blood draw is a major deterrent for many in a clinical setting, resulting in suboptimal adherence in diseases that require monitoring through blood^8^.

Alternatively, modern imaging approaches such as MRI, PET, or CT scans, despite their respective strengths including noninvasiveness, often provide little biomolecular information. The same tension and need for technological innovation extend into preclinical models. Naturally, the benefit of preclinical models is that we have access to a variety of observation tools and rely less on liquid biopsy, yet each alternative still has its own drawbacks. *Postmortem* histochemistry is wasteful of animal lives and has limited ability to track changes dynamically; if the process of interest is heterogeneous across individual animals, it’s especially challenging to reconstruct time courses from cohorts terminated at different time points. On the other hand, fluorescence imaging, coupled with genetically encoded indicators, has become a powerful staple in model biology, yet that typically requires invasive surgeries, which might interfere with the very process one is to observe, or preclude long-term tracking due to the drifting of optical components or fibrosis around them^9,10^. Finally, bioluminescence imaging using reporter proteins such as firefly luciferase (FLuc) or NanoLuciferase (NanoLuc)^11^ offers the least invasive solution. However, here we are limited by the need to supply a chemical substrate, the dynamics of which might confound interpretation; anesthetization is often needed as well, to compensate for the attenuated light emission from deep tissues^12^. Furthermore, due to spectral overlap, only two to three channels can be simultaneously observed live in both fluorescence and bioluminescence imaging, in contrast to the high-dimensional data from liquid biopsy and *postmortem* analysis, and both require expensive specialized equipment for *in situ* imaging. Alternatively, information can also be gained from blood sampling, yet blood collection is operationally difficult and stressful for the animal and limits collection frequency, especially in small rodents, where even a small volume collection makes up a significant fraction of total blood volume. Furthermore, we are again limited to what markers naturally exist and cannot always determine where a signal originates from^13,14^. To address these gaps, we sought to build a method to interrogate biomolecular cues in the least invasive mode of monitoring—via urine sampling—and to imbue urinalysis with some of the monitoring capabilities afforded by the other methods.

A systematic comparison of the observation approaches mentioned above, especially the less invasive ones, makes clear the potential of our tool demonstrated below (Fig. 1A). Specifically, we were inspired by synthetic biology’s history of empowering urine biopsy, ranging from mass-barcoded peptides^15,16^ to fluorescent reporters^17^, to microbe-secreted signals that can filter into the urine^18,19^. These approaches are great at probing the cellular microenvironment to look for effects such as proteolytic dysregulation or checkpoint blockages in various cancers. Such works show the promise of engineered or exogenous proteins as synthetic biomarkers for long-term, noninvasive monitoring of biomolecular information in living animals. Yet, current approaches predominantly rely on exogenously delivered synthetic proteins or engineered cells that cannot be used to directly probe intracellular phenomena in the target tissue, a crucial domain for biology ranging from cancer biology to developmental biology and regenerative medicine. Some require modified amino acids for mass-barcoding^15,16^, which cannot be genetically encoded for intracellular monitoring. Others, however, do rely on secreted genetically encoded proteins such as Gaussia luciferase (Gluc)^20^ or NanoLuc^19^, suggesting an opportunity to address an unfulfilled promise for intracellular monitoring. Using this class of secreted reporters as the launching point, we developed **<u>P</u>**roteins **<u>HA</u>**rnessed for **<u>R</u>**enal **<u>O</u>**utput **<u>S</u>**ampling (PHAROS), a genetically encoded suite of synthetic reporters for urinalysis. We achieved scalable multiplexing using widely accessible laboratory techniques, compatibility in multiple organs, and promising results for cancer detection. We envision that PHAROS will transform urine biopsy in the same way that GFP transformed microscopy.

**Figure 1:**
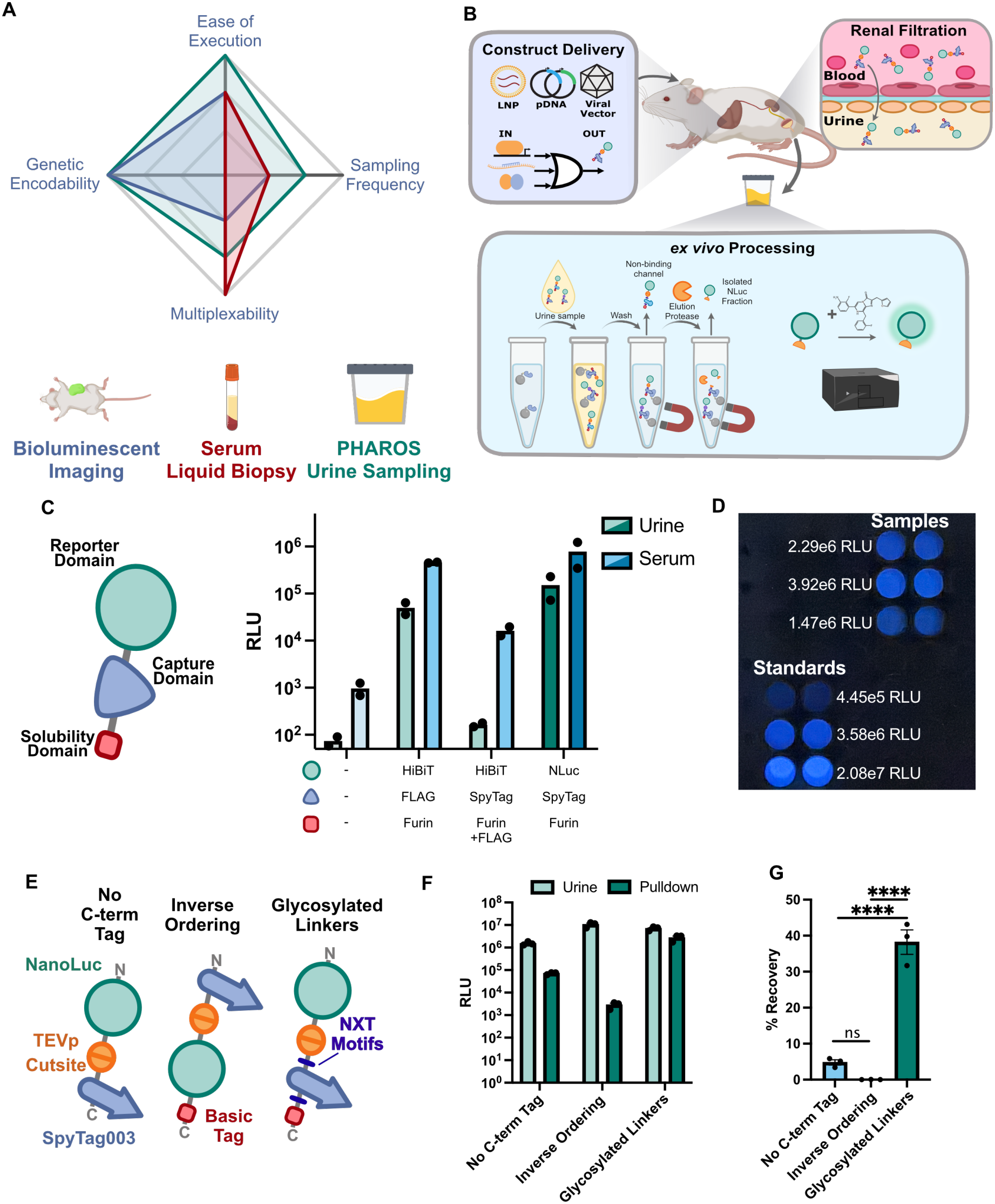
Design of Urinary Biomarkers for Intracellular Monitoring. **(A**) Comparison of noninvasive approaches highlights the need for approaches that can be scaled for genetic encodability, such as luciferases (blue), while offering multiplexed outputs akin to traditional liquid biopsy from serum (red). Urine sampling of synthetic biomarkers (green) can fill these gaps while providing simple collection and increased sampling frequency. (**B**) Synthetic urinary biomarkers can be delivered using various traditional gene and transcript delivery methods encoding a programmable reporter system to monitor desired cellular events (upper left). Upon activation, engineered biomarkers secrete from cells and enter circulation, where they are filtered by the kidney to the urine (upper right). Biomarker design allows for bead-based pull-down enrichment and proteolytic elution (lower). (**C**) Basic urinary biomarker designs contain key components for biomarker capture and quantification *ex vivo*, as well as for improving solubility (left). Variants with HiBiT split luciferase and secreted NanoLuc for reporter domains, FLAG tag and SpyTag003 for capture domains, and furin scar and FLAG sequences for solubility domains were tested via hydrodynamic gene delivery (HGD) in mice (n=2) and compared to an untransfected cohort (saline only). 3 µL of urine or serum was diluted in 1x PBS to a final volume of 100 µL, and luminescence measured via microplate reader. Each dot represents one mouse fluid sample taken 6 hours after plasmid injection. (**D**) Smartphone images of cell culture media standards and liver-originated urine samples containing urinary biomarkers. Images taken with an iPhone 18 Pro with a 10 s exposure time and quantified by blue pixel intensity. Standard well luminescence determined by microplate reader prior to imaging. (**E**) Alternative PHAROS designs to improve stability of capture domains during renal filtration, including variants without additional solubility domains (left), flipped N- to C-terminal domain ordering (middle), and additional canonical ‘NXT’ glycosylation sites flanking the capture domain, SpyTag003 (right). (**F**) Urine samples and subsequent bead isolation from urine of mice receiving a plasmid dose of 10 µg of different PHAROS variants via HGD (n=3). Each dot represents the luminescent signal from one 5 µL urine sample from one mouse collected 6 hours after plasmid injection (light green) or the eluted luciferase signal following processing with SpyCatcher003 and TEVp on magnetic beads (dark green). (**G**) Recovery of each PHAROS variant tested following bead isolation as a percent of the original 5 µL urine sample signal. In comparisons between variants using a one-way ANOVA with Tukey’s test on log-transformed values, p < 0.0001 (‘NXT’ vs No C-term and ‘NXT’ vs Inverse) and p= 0.29858 (No C-term vs Inverse). **** p < 0.0001.

## Results

### Development of protein biomarker for urinary readouts

To develop a synthetic biomarker platform, we reasoned such a system requires a molecular intracellular input to initiate biomarker production, which will then be reliably secreted, enter circulation, efficiently filter into the urine, and be consistently quantified from urine (Fig. 1B). Towards this, we used NanoLuc as our key reporter protein given its reliability and extremely high sensitivity. To facilitate NanoLuc’s separation from the urine and downstream processing, we fused our enzymatic reporter domain with a capture domain for bead-based enrichment. We also added a solubility domain to stabilize unstructured regions of binding tails (Fig. 1C).

To ascertain the molecular weight cutoffs in our specific case^21–23^, we tested two forms of NanoLuc as our reporter domain, a secreted full-length NanoLuc and an 11-residue split variant (HiBiT), which self-assembles with its cognate (LgBiT) upon incubation^24^. We took advantage of the small footprint of HiBiT and tested whether we could boost signal using 3 tandem copies of it (Fig. S1). We also tested 3xFLAG tag and SpyTag003^25^ as noncovalent and covalent capture domains, respectively. Because we expect the short length of HiBiT would negatively impact secretion, we fused the designs to a transmembrane domain via a furin-cleavable linker, which would be cleaved in the trans-Golgi to free the protein from the membrane^26^. The secreted protein is produced with an additional positively charged tail left by furin cleavage, acting as the solubility domain. Finally, we included a full-length NanoLuc design with a SpyTag003 capture domain and a furin-scar solubility domain (Fig. S2). We first ensured luminescence could be measured reliably from various buffers and from dilute urine and blood samples, finding a dilution of 10-20x gave the best recovery of signal, though all diluted urine samples showed a slight decrease in maximum luminescence (Fig. S3). These designs were encoded on plasmids and delivered via hydrodynamic gene delivery (HGD)^27,28^ to mouse livers and showed variable success, with FLAG-3x-HiBiT showing promising serum and urine values while FLAG-HiBiT-SpyTag showed reduced serum levels and minimal urine detection. However, NanoLuc-SpyTag demonstrated substantially higher serum and urine values, suggesting that it is still adequately below the cutoff for renal filtration. The higher NanoLuc signal relative to HiBiT could be due to NanoLuc’s better solubility and stability in circulation and in urine, or the higher activity of full-length NanoLuc over the reconstituted split enzyme (Fig. 1C). Parallel cell culture testing in dilute conditions demonstrated the covalent SpyTag003 tag recovered the reporter domain better than antibody binding against noncovalent tags (Fig. S4). Therefore, all future designs solely rely on full-length NanoLuc and covalent tags. NanoLuc-SpyTag luminescence could even be captured using a smartphone, suggesting PHAROS’s potential compatibility with low-resource deployments (Fig. 1D).

We performed additional characterization and optimization of the NanoLuc-SpyTag design using the following quantification pipeline. The synthetic fusion protein was pulled down from urine or serum samples using its corresponding binder, SpyCatcher003. The binder was biotinylated and conjugated to streptavidin-coated magnetic beads. To efficiently recover the reporter domain from the covalently linked NanoLuc-SpyTag-SpyCatcher complex, we then added a proteolytic site between the tag and the rest of the construct (Fig. 1E and Fig. S2). Here, we used the well-studied, highly specific tobacco etch virus protease (TEVp) and its corresponding cleavage site^29,30^. Unprocessed urinary NanoLuc signal was strong from all mice, but when we attempted to enrich it using the tag, virtually no protein was recovered in the urine while serum samples offered substantial recovery (Fig. S5), suggesting partial biomarker degradation and loss of coupling between the reporter domain and capture domain during renal filtration. To improve this, we tested various designs that aimed to remove or protect potential degradation entry points such as the furin scar solubilization domain, inverting the order to change the exposed termini, and adding in NXT glycosylation motifs flanking SpyTag003 (Fig. 1E and Fig. S2). These designs were screened again via HGD, where the removal of the furin scar solubilization domain resulted in significant expression reduction but improved pulldown recovery, while inverting domain ordering did not significantly benefit pulldown efficiency. Most notably, the NXT motifs markedly improved pulldown efficiency from the urine while maintaining overall urine levels (Fig. 1F-G). This architecture of NanoLuc-tev-NXT-SpyTag003-NXT-FurinScar was adopted as the standard design for PHAROS and used throughout the rest of the manuscript.

### Urine redouts from multimodal delivery and multiorgan strategies

In addition to transient plasmid delivery through HGD, we tested PHAROS in delivery scenarios more representative of actual use cases. First, we tested whether PHAROS performance would be consistent over longer terms, which would be useful for longitudinal tracking, and whether it would negatively affect the host. We delivered a constitutively expressed PHAROS encoded on a Sleeping Beauty transposon plasmid alongside a plasmid encoding the corresponding transposase via HGD, to integrate the PHAROS-expressing cassette into the genome of liver cells (Fig. 1A). The initial transient spike in the urinary output is consistent with expression from the non-integrated plasmids^31,32^. The output subsided to a stable level and sustained that level for weeks, without any signs of systemic toxicity as measured by body weight (Fig. S6).

For more clinical relevance, we sought to deliver PHAROS using mRNA lipid nanoparticles (mRNA-LNPs), an emerging delivery modality with promising uses in numerous biomedical applications. We started with systemic delivery, targeting the liver and spleen predominantly, using the FDA-approved D-Lin-MC3-DMA LNP formulation^33,34^. We validated LNP production via encapsulation efficiency and particle size distribution (Fig. S7). We delivered mRNA encoding constitutively expressed PHAROS intravenously (i.v.) and collected urine after 4 hours. A strong urine signal was observed with a ∼5,000-fold increase over baseline urine collected prior to injection (Fig. 2B).

**Figure 2:**
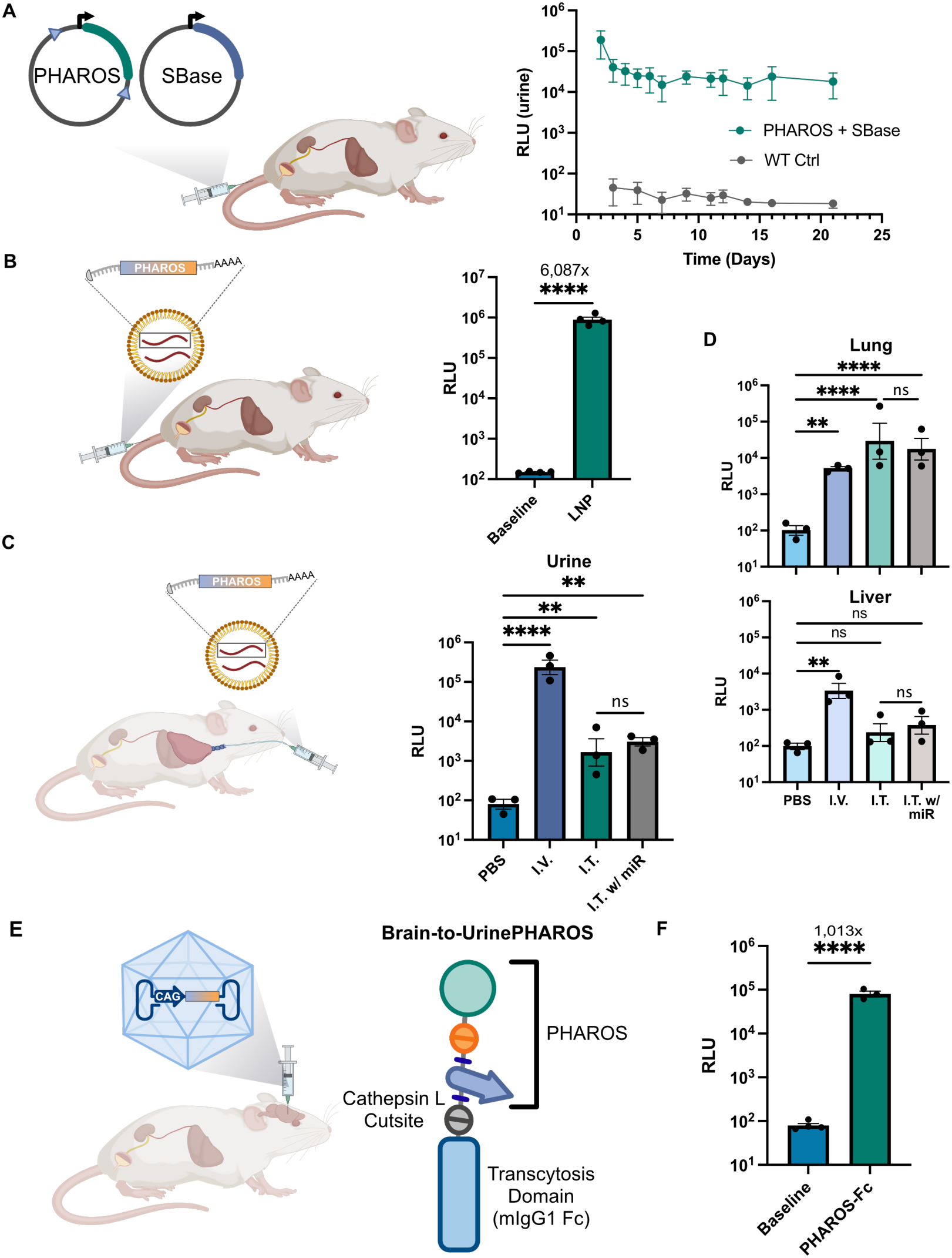
Applying PHAROS in multiple tissues with various delivery modalities. (**A**) Long-term expression of PHAROS from the liver where 20 µg of CMV-PHAROS and 10 µg of Sleeping Beauty transposase plasmid were delivered via HGD to female BALB/c mice (n = 10) and compared to a WT control (n = 4) for 21 days. (**B**) PHAROS compatibility with mRNA-LNP delivery via tail vein (i.v.) injection of 10 µg of encapsulated mRNA (∼0.5 mg/kg) into female BALB/c mice (n = 4). Urine collected 4 hours after injection and luminescence comparison between urine samples before and after injection was performed via two-tailed t-test on log-transformed luminescence values, p < 0.0001. (**C**) PHAROS capability to filter to the urine from lung tissue demonstrated as LNP delivery via intratracheal instillation (i.t.) of 10 µg of encapsulated RNA with or without miR-122 binding sites to repress off-target liver signal and compared to 10 µg dose given i.v. Comparison with control group performed with a one-way ANOVA with Tukey’s test on log-transformed data shows p < 0.0001 (PBS vs i.v.), p = 0.0060 (PBS vs. i.t.), p = 0.0020 (PBS vs. i.t. w/ miR122) and p = 0.8082 (i.t. vs i.t. w/ miR122). (**D**) Protein secretion from perfused dissected lung and liver and comparison to PBS only control, p = 0.0012 (Lung PBS vs Lung i.v.), p < 0.0001 (Lung PBS vs Lung i.t. and Lung PBS vs Lung i.t w/ miR), p = 0.9295 (Lung i.t. vs Lung i.t. w/ miR) and p = 0.0033 (Liver PBS vs Liver i.v.), p = 0.7263 (Liver PBS vs Liver i.t.), p = 0.4071 (Liver PBS vs Liver i.t. w/ miR), p = 0.9443 (Liver i.t. vs Liver i.t. w/ miR) using a 2-way ANOVA with Tukey’s test. (**E**) Brain-exporting PHAROS design consists of PHAROS fused to mIgG1 Fc domain via a cathepsin-L-cleavable linker to be cleaved during transcytosis across the BBB. (**F**) Brain-to-Urine PHAROS urine signals 3 weeks following injection of 10^10^ vg into the mPOA of female BALB/c mice (n =3) and compared to noninjected control (n = 4) with p < 0.0001 via Student’s t-test on log-transformed values. ** p < 0.01. *** p < 0.001. **** p < 0.0001.

Because we envision PHAROS to be a broadly applicable tool, we wanted to test it not only using different vectors but also from organs other than the liver, the most straightforward starting point. We chose to first expand to the lung as a relatively accessible model organ, because its high vascularization might favor the transport of PHAROS to the kidney, and the ability to target it through the nasal and tracheal routes avoids off-target liver expression common for systemic delivery routes. We delivered mRNA-LNP encoding constitutively expressed PHAROS to the lung via intratracheal instillation (i.t.), where we saw moderate urine signal after 4 hours as well (Fig. 2C). This signal is unlikely to have originated from the liver based on three observations. First, compared to i.v. control, we saw a marked reduction in urine signal strength, suggesting that i.t. delivery might have indeed reduced the liver expression of PHAROS. Second, perfused organs collected 24 hours post-delivery and incubated in PBS demonstrated little signal from the liver and much stronger signal from the lung (Fig. 2D). Third, we compared the default PHAROS construct to one that included 5x binding sites in its 3’ UTR for the liver-specific microRNA-122 (miR-122). This is a canonical liver detargeting design, which would substantially degrade mRNA delivered into liver cells^35^. We saw comparable urine, lung, and liver signals under the i.t. condition between the original and the miR-122-inhibitable constructs, suggesting the background liver signal is likely due to factors unrelated to PHAROS expression in the liver, such as systemically circulating PHAROS, whereas the urine signal is more likely to be derived from the lung than contaminated by liver production.

Lastly, we intentionally aimed to demonstrate PHAROS in an impactful yet more challenging direction: reporting on signals in the brain so that it needs to overcome additional transport challenges. There have been inspiring advances in engineered proteins for brain-to-blood reporting, and we asked whether we could reconcile their design with the renal filtration requirement for PHAROS. The recent work achieved brain efflux of a protein reporter tagged with an mIgG1 Fc domain across the blood-brain-barrier (BBB) mediated by the neonatal FcR^36^. However, renal filtration of this design would likely be limited due to the size of the additional Fc domain, as indicated by its known long half-life in circulation^36,37^. To overcome this limitation, we included a cathepsin cleavage site between the mIgG1 domain and PHAROS architecture to be cleaved during transcytosis^38^, deemed brain-to-urine PHAROS (Fig. 2E). We chose cathepsin L based on its presence in the early and recycling endosomes, the early stages of transcytosis, where we hypothesized it could cleave PHAROS from the mIgG1 Fc domain once successfully routed to the transcytosis pathway to free PHAROS for efficient renal filtration^39–42^. The brain testing also gave us the opportunity to test one more delivery vector, adeno-associated virus (AAV), arguably the most promising vector for gene therapy and commonly used in basic research. We delivered brain-to-urine PHAROS to the mouse medial preoptic area of the brain via stereotaxic injection of AAV-DJ, a synthetic capsid used for its high transduction efficiency and broad tropism^43^ (Fig. 2E). 3 weeks following injection, mice receiving PHAROS showed urine signals ∼1,000-fold above baseline (Fig. 2F). The results suggest that our synthesis of PHAROS with existing transcytosis motifs could potentially restore renal filtration and enable noninvasive urinary monitoring of molecular events in the brain.

### Multiplexing urinary readouts via enzymatic binding and cleavage

In addition to a signal responding to the pathway of interest, we need at least another constitutive normalizing signal to account for factors such as urine volume fluctuation and delivery efficiency differences. Furthermore, it is common practice to monitor multiple signals in liquid biopsy to improve its sensitivity/accuracy. In addition to maximizing signals, our choice of the standard PHAROS architecture also accounted for the potential to multiplex. We reasoned that different fractions of PHAROS could be pulled down from a single urine sample using orthogonal capture domains and their cognate binders, from which sub-fractions could be eluted using orthogonal proteases and their cognate cleavage sites. We would achieve *n* x *m* channels using *n* binders and *m* proteases (Fig. 3A). We opted to leverage SnoopTagV2^44,45^, a covalent binding tag orthogonal to SpyTag003, as an example to expand our binder pool. We also included HRV 3C protease (HRVp), a commonly used protease for epitope tag removal in protein purification orthogonal to TEVp^39^ (Fig. 3A). We compared PHAROS recovery time courses using both SpyTag003- and SnoopTag-based pull-down to determine optimal enrichment protocols (Fig. 3B). We similarly tracked protein recovery using HRVp and TEVp protease incubation at various doses and identified optimal incubation times (Fig. S8). We created four PHAROS variants with all combinations of tags and cleavage sites and expressed them constitutively from mouse livers via plasmid HGD. Collected urine samples demonstrated efficient on-target recovery and minimal off-target cross-reactivity, providing four orthogonal channels ready for future use and a pathway towards even more (Fig. 3C).

**Figure 3:**
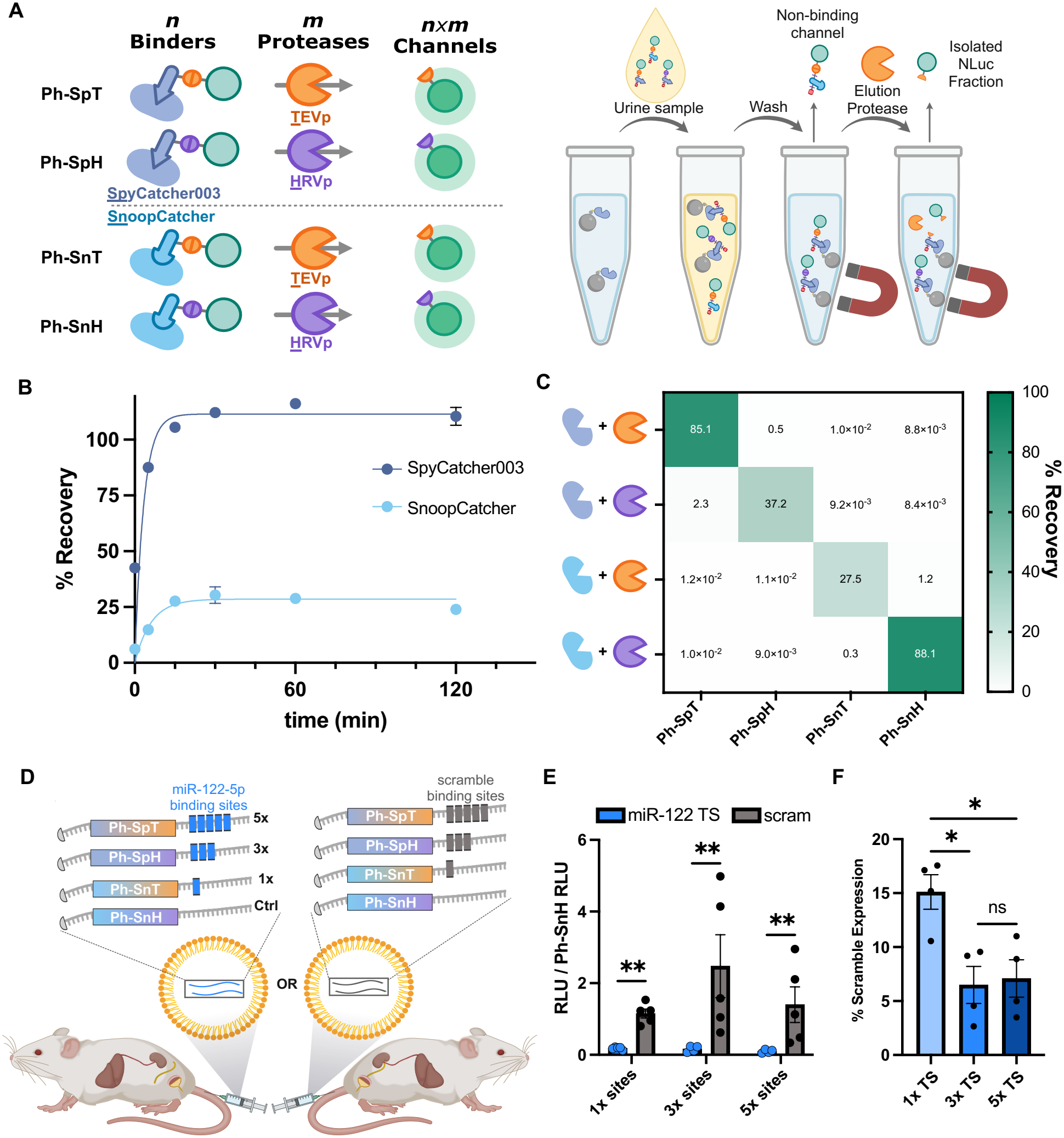
Designing PHAROS for multiplexed urinary outputs. (**A**) Multiplexing biomarkers achieved by using orthogonal isopeptide-bond forming Catcher/Tag pairs, SpyCatcher003/SpyTag003 and SnoopCatcher/SnoopTagV2. Further multiplexing within a single binding channel produced via site-specific viral proteases for specific cleavage of NanoLuc reporter domain from bead-catcher complexes, yielding an *n*-binder x *m*-protease matrix of orthogonal biomarkers (left). Individual channels can be isolated using a modified immunoprecipitation assay in which Catcher conjugated to magnetic beads can pull-down cognate binder fractions and treatment with one protease can elute only the desired channel (right). (**B**) Time course of Catcher saturation for both SpyCatcher003 and SnoopCatcher systems in which 12.5 µL of a 20% bead slurry was treated with 5 µg or 15 µg of a biotinylated SpyCatcher or SnoopCatcher, respectively. (**C**) Four PHAROS variants (columns) show high specificity for corresponding Catcher-protease pair (row). Values presented as percent recovery from 10 µL volume urine samples collected from female BALB/c mice (n = 3) receiving 10 µg plasmid of a single PHAROS variant via HGD. Recovery calculated based on 1 µL urine sample RLU to minimize effects of urine on luminescent reading. (**D**) Simultaneous screening of three sets of miR-122-5p binding arrays for liver detargeting of mRNA-LNPs was performed in a single cohort of female BALB/c mice (n =5) and compared to a cohort receiving all the same PHAROS variants with scrambled miR arrays (n = 5). (**E**) Mice receiving 20 µg mRNA-LNP injections (5 µg each variant, total dose ∼1 mg/kg) with miR-122-5p array show lower overall signal normalized to a no-binding site control for delivery variability. One outlier was removed from analysis from miR-122-5p cohort by ROUT outlier test with Q = 0.1%. p = 0.0018 for miR vs scram comparisons for all binding site arrays from 2-way ANOVA with Sidak’s test on delivery-normalized signal (left). (**F**) miRNA-mediated signal repression measured by PHAROS outputs represented as a percentage of the corresponding scrambled channel showing improved repression with additional miR-122-5p binding sites, p = 0.0139 (1x site vs 3x site), p = 0.0203 (1x site vs 5x site), and p = 0.9660 (3x site vs 5x site) by one-way ANOVA with Tukey’s test. * p < 0.05. ** p < 0.01.

As a proof of principle for multiplex readouts, we applied PHAROS to monitor protein expression levels from systemic mRNA-LNP engineered with 3’ UTR miR-122 binding sites. Here, we demonstrated *in vivo* screening of 3 mRNAs with 5x, 3x, or 1x copies of miR-122 binding sites, because the number of such binding sites has been the subject of previous works that optimized liver detargeting^35,46,47^. The fourth, with no binding sites, was reserved as a normalizer to control for delivery variability between animals, urine volume fluctuation, and other factors that would affect general PHAROS signal. We first validated this approach in cell culture with Huh7 liver cells via mRNA transfection of pooled transcripts (Fig. S9). Following successful validation, we pooled and injected equal quantities of the miR-regulated mRNA LNPs into mice. To account for differences in recovery efficiencies between different PHAROS channels, each was compared to the corresponding PHAROS variant in a separate cohort receiving the same transcripts but with all scrambled binding sites no longer targeted by miR-122 (Fig. 3D). The miR-122-targeted group (post-normalization to the no-binding-site control) shows a marked decrease in overall PHAROS output relative to their scrambled control, suggesting strong liver suppression (Fig. 3E). Further normalization of the miR-122-targeted groups to the scrambled control revealed that a single miR-122 binding site reduces PHAROS signal to 15%, further reduced to 7% with additional binding sites (3x or 5x) (Fig. 3F). The individual levels of reduction and their relation to the number of binding sites are consistent with those quantified using traditional luminescent imaging-based approaches^35^.

### Monitoring intracellular activity via urinary readout for cancer detection

To demonstrate the utility of urinary biomarkers for noninvasive probing of cellular pathway changes, we opted to use PHAROS for oncogene detection by targeting the common oncogenic KRAS mutation^48,49^ in a metastatic mouse model of colorectal cancer (CRC) (Fig. 4A). To profile KRAS overactivity, we screened several transcription factors downstream of RAS activation, namely the MAPK/ERK pathway, and found the Py2 enhancer as the best genetic sensor to drive PHAROS expression activated by a combination of AP-1 and Elk-1 downstream of the KRAS-induced MAPK pathway as a proxy for KRAS mutation sensing^50^ (Fig. 4A and Fig. S10). Two versions of the KRAS-sensing cassette were screened for detecting KRAS overactivity in tumor cells, one with a Py2-Ph-SpT gene oriented divergently from a constitutive normalizing control CMV-Ph-SpH and one in a sequential orientation. The cassette with sequential orientation demonstrated a lower ratio of normalized signal but demonstrated higher discrimination between KRAS^G13D^ mutant-driven HCT116 cells and wild-type KRAS HEK293 and Colo320DM cells. Thus, the sequential design was used for *in vivo* testing (Fig. 4A and S10).

**Figure 4:**
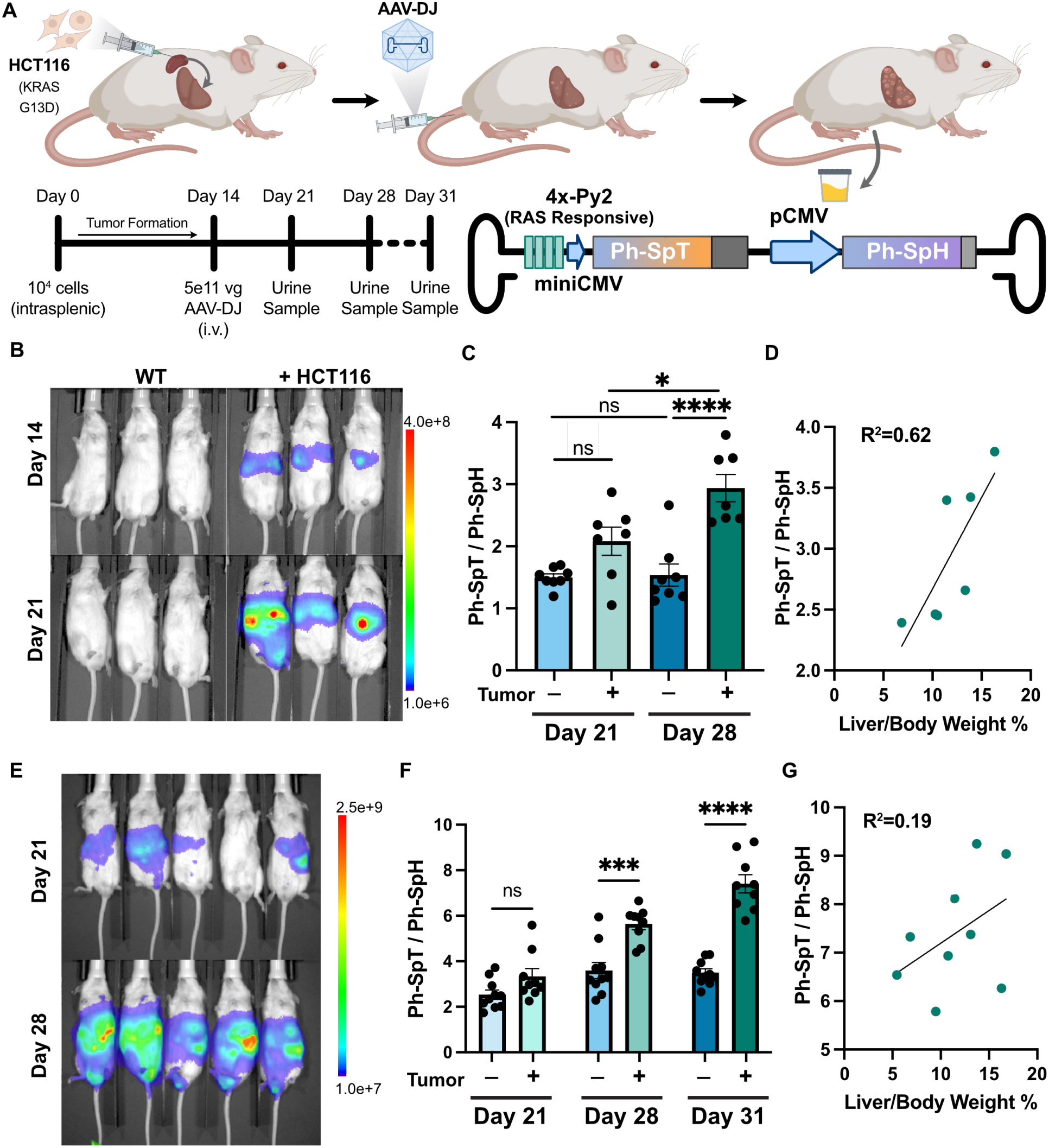
PHAROS enables urinary readout of oncogenic pathway activity in liver. (**A**) Metastatic model of colorectal cancer (CRC) performed by intrasplenic injection of 10^4^ HCT116 cells. Metastasis allowed for 14 days before delivery of 5 x 10^11^ vg AAV-DJ KRAS-sensing cassette via i.v. injection. Urine samples were collected 7 and 14 days after AAV delivery (21 and 28 days post cell injection, respectively) (upper and lower left). KRAS overactivity is sensed via downstream AP-1 activation using 4x-Py2 gene enhancer sequence upstream of a miniCMV promoter driving Ph-SpT variant alongside a constitutive Ph-SpH variant to control for delivery variability and urine volume fluctuation (lower right). (**B**) Sample BLI of wild-type male NSG mice (n = 8) and mice receiving 10^4^ HCT116 cells (n = 7). Representative sample shown following intraperitoneal injection (i.p.) of 3 mg d-luciferin and imaged under IVIS following 10-minute incubation. Images processed using AuraAnalysis software. (**C**) PHAROS urine signal of AP-1/KRAS activity normalized to constitutive control for both wild-type and HCT116-implanted mice at 21 days and 28 days post-implantation, p = 0.1202 (Day 21 WT vs Tumor), p < 0.0001 (Day 28 WT vs Tumor), p = 0.9984 (Day 21 WT vs Day 28 WT), and p = 0.0142 (Day 21 Tumor vs Day 28 Tumor) by 2-way ANOVA with Tukey’s test. (**D**) Correlation of PHAROS performance with liver-to-body weight percentage as a quantification of tumor burden for liver-enriched metastasis cohort. (**E**) Sample BLI of mice receiving 10^4^ HCT116 cells (n = 9) where metastasis is widespread. (**F**) PHAROS urine signal of AP-1/KRAS activity normalized to constitutive control for both wild-type (n = 10) and HCT116-implanted mice (n = 9) at 21, 28, and 31 days post-implantation, p = 0.0733 (Day 21 WT vs Tumor), p = 0.0002 (Day 28 WT vs Tumor), and p < 0.0001 (Day 31 WT vs Tumor) by 2-way ANOVA with Tukey’s test. (**G**) Correlation of PHAROS with liver-to-body weight percentage for widespread metastasis cohort. * p < 0.05. ** p < 0.01. *** p < 0.001. **** p < 0.0001.

To test the ability of PHAROS to sense tumors via oncogenic pathways *in vivo*, we began with a smaller scale study in which we delivered FLuc-expressing HCT116 cells via intrasplenic injection^51^ and allowed them to metastasize to the liver over 14 days before validating via weekly bioluminescent imaging (Fig. 4B and Fig. S11). We systemically injected AAV-DJ encoding the sequential dual-PHAROS cassette to all mice. As a negative control, we also injected wild-type mice with an equal dose of AAV. Initial urine collected from the mice injected with HCT116 cells showed a significant increase in the ratio of KRAS-activated Ph-SpT relative to the constitutive Ph-SpH at both day 21 and 28 (7 and 14 days post-AAV injection, respectively) compared to healthy mice, with the difference becoming more pronounced at day 28 (Fig. 4C). To quantify the ability of PHAROS to distinguish KRAS hyperactivity in the liver, we performed an ROC analysis using the PHAROS values from 14 days post-injection, showing an AUC (area under the curve) of 0.93, indicative of a low false-positive and false-negative rate (Fig. S12). Finally, given that most metastasis was isolated to the liver, we reasoned that KRAS hyperactivity, and therefore PHAROS signal, would scale with liver tumor burden, measured as the ratio of liver weight to total body weight. We indeed observed a correlation between PHAROS signal and tumor burden in affected mice (Fig. 4D), indicating PHAROS can provide a noninvasive quantitative readout for intravital oncogene activities. We then repeated the study with larger cohort sizes and more aggressive metastatic condition. We found that in cases where metastasis is not well isolated to the liver (Fig. 4E), PHAROS delivered systemically was still able to robustly identify mice with tumor burden via urine sampling, with comparable performance progression over time as the previous case (Fig. 4F). ROC analysis shows improved classification between healthy mice and those with significant tumor burden at later time points (Fig. S12). However, in this case, PHAROS signal showed only a weak correlation with liver tumor burden (Fig. 4G), likely due to tumor presence outside of the liver.

## Discussion

Noninvasive probing of intracellular phenomena *in vivo* is key to understanding physiological responses to environmental changes and disease progression. We engineered a protein architecture for a genetically encodable urinary biomarker that can be directly coupled to cellular events, like a fluorescent protein, while offering noninvasive readouts and multiplexed signals. This approach yields a suite of biomarkers that can be easily adopted for custom urinalysis that unlocks molecular insights from a variety of tissues and intracellular states. We demonstrated quantification of signals from the urine probing mRNA regulation via miRNA-mediated degradation and oncogenic pathway overactivation via existing transcriptional enhancers. PHAROS ability to pass into circulation from various tissues likely makes it applicable in many somatic tissues, and future work could demonstrate applications in skeletal muscle, heart, pancreatic, or intestinal tissues. Additionally, future work to expand brain-to-urine PHAROS for application in other brain regions and areas of the CNS could greatly expand the application space for neuronal monitoring via urine sampling. Moreover, given *x* number of conditions to be tested and assuming an adequate number of orthogonal channels, traditional approaches would require *x + 1* cohorts, whereas PHAROS would always require only *2* cohorts. The more conditions there are, the more animals PHAROS would save (to the limit that each channel still generates a signal above the baseline after sub-fractioning one urine sample). Because all these conditions will be compared in the same individual animals, PHAROS would also increase the statistical power by enabling paired comparison that would cancel out idiosyncratic factors, in contrast to the unpaired, cross-cohort comparison of traditional methods. Some of the most immediate uses include screening LNP or mRNA libraries to provide dynamic information about payload production that is not possible using any existing methods. Further development of PHAROS might also lead to clinically compatible tools for the noninvasive diagnosis of diseases such as cancer, where reliable early diagnosis often leads to potentially curative interventions.

Because PARHOS processing is a bead-binding assay that relies on standard biochemical procedures, it is easily adoptable. This approach can turn intracellular studies into a simple benchtop system that can be scaled from single-tube to well-plate designs with ease. The designs shown here demonstrate a 4-channel system using two binders and two proteases; however, the reporter space of PHAROS could be feasibly scaled up dramatically by introducing new binding and protease channels to a larger *m* x *n* matrix of possible channels for simultaneous detection of tens of unique signals. Numerous covalent catcher-tag pairs have been developed^52,53^, and viral diversity offers a plethora of site-specific proteases that allow for significant expansion^29^. There are limitations, however, to this approach. Cross-binder ratios, namely normalization of SpT values by the SnT channel, likely cannot control for variability in *ex vivo* processing as well as normalizing between the same binders, such as SpT and SpH channels, leading to potentially higher error for these analyses. However, for large differences in signal, such as those demonstrated by miR-122-mediated suppression, this effect does not pose much of an issue. In addition, systemic delivery of vectors without sufficient cell-type targeting sacrifices significant spatial data that could be collected using other methods. This can be mitigated by leveraging cell-specific targeting approaches such as engineering AAV capsids or tissue-specific promoters. Alternatively, this limitation could be mitigated by generating genetic mouse strains that express PHAROS for activation in select tissues using recombinase-based approaches. Nevertheless, merging compatibility with existing reporter systems and the ability to scale up channel outputs, PHAROS has the capacity to dramatically expand longitudinal *in vivo* studies, all while minimizing research burden and subject numbers.

## Acknowledgments

We thank the members of the Gao laboratory for discussion and advice. We thank Jamie Blum, Ell Schulman, and Ryan Kong of the Sattely laboratory at Stanford University and the Stanford VSC for support with animal procedures, housing, and husbandry. We thank Sriya Chitti and Michael Fischbach for assistance in formulating custom LNPs. We thank Noah Eckman for technical support with DLS assays. We thank Jonathan Z. Long and Eric A. Appel for scientific input and advice. We thank the Stanford Gene and Viral Vector Core for AAV generation and Stanford Trangenic, Knockout, and Tumor Model Center for their assistance in generating metastatic tumor models.

## Author contributions

C.C.C. and X.J.G. conceptualized and designed the study. C.C.C. and X.J.G. performed and analyzed experiments with assistance from M.S., for SBase-mediated delivery and urine collection, M.S., M.Z., and U.M.E. for SBase-mediated delivery and tumor tracking experiements, K.B. for assistance in pull-down binding assay optimization, Y.L. for lung LNP delivery, and R.Y. and N.M.S. for brain stereotaxic injections. D.M., L.L., and R.D. advised on SBase delivery experiments and tumor modeling experiments. C.C.C. and X.J.G. wrote the manuscript with input and revisions from all authors.

## Resource availability

All DNA constructs will be available from Addgene (https://www.addgene.org/Xiaojing_Gao/), and cell lines will be available from X.J.G. under a material transfer agreement with Sanford University. The datasets generated and analyzed during the current study are available upon request from the corresponding author.

## Materials and Methods

### Animals

Animal studies were conducted at Stanford University with the approval of the Stanford Administrative Panel on Laboratory Animal Care (#34609 and #34867). Mice were housed in ventilated cages and subjected to a 12/12 hour light dark cycle. Temperatures were kept between 20-22°C and relative humidity between 35-50%. Female mice were used throughout screening and testing of various designs. Male mice were used for tumor implantation studies.

### Plasmid generation

All plasmids were constructed using general practices. Backbones were linearized via restriction digestion, and inserts were generated using PCR, or purchased from Twist Bioscience. All new plasmids used in this study will be deposited with annotations to Addgene (https://www.addgene.org/Xiaojing_Gao/).

### Adeno-associated virus (AAV) generation

The AAVs were manufactured through the Stanford Gene Vector and Virus Core (GVVC). Plasmids were grown up in 40 mL cultures of LB and then extracted using Plasmid Plus midiprep kit (QIAGEN 12943), as per the manufacturer’s instructions. GVVC produced a set of AAVs with the AAV-DJ serotype. The AAV titers were measured by qPCR: AAV-DJ-CC736: 1.27×10^13^ vg/mL, AAV-DJ-CC821: 6.12×10^13^ vg/mL. To ensure function, the two AAV-DJ samples were used to transduce HEK293 cells in a 24-well cell culture treated plate at different multiplicities of infection (MOI) ranging from 100,000 to 1,000. After 3 days of culture, 5 µL of cell supernatant was collected and screened for NanoLuciferase activity.

### Tissue culture

Human Embryonic Kidney (HEK) 293 cells (ATCC, CRL-1573) and Colo320DM cells (ATCC, CCL-220) were cultured in standard culture conditions (37°C and 5% CO2) in Dulbecco’s Modified Eagle Media (DMEM)(GenDEPOT CM001-050), supplemented with 10% Fetal Bovine Serum (FBS, Thermo Fisher; catalog# FB12999102), 1X Pen/Strep (Genesee; catalog# 25-512), 1X non-essential amino acids (Genesee; catalog# 25-536), and 1X sodium pyruvate (Santa Cruz Biotechnology; catalog# sc-286966). HCT116 cells (ATCC CCL-247) were cultured in standard culture conditions in McCoy 5a Medium Modified (ATCC 30-2007) supplemented with 10% FBS and 1x Pen/Strep. All cells tested negative for mycoplasma.

### pDNA transient transfection

HEK293 cells were cultured in 96-well tissue-culture treated plates under standard culture conditions. At 70-90% confluency, cells were transiently transfected with plasmids using the jetOPTIMUS® DNA transfection Reagent (Polyplus transfection; catalog# 117-15), as per manufacturer’s protocol. For transfections of AAV plasmids, HEK293, Colo320DM and HCT116 cells were cultured in 96-well tissue-culture treated plated under standard culture conditions. At 70-90% confluency, cells were transiently transfected with plasmids using Lipofectamine 3000 as per manufacturer’s protocol.

### Hydrodynamic gene delivery *in vivo*

Female BALB/c (Jackson #000651) mice 8 or 12 weeks of age were randomly assigned to each experimental group. Mice were warmed under a gentle heating lamp for 5 minutes prior to injection to dilate the tail vein. Plasmids for delivery were diluted in 2 mL Trans-IT EE delivery solution (Mirus, MIR 5340) and loaded into 3 mL syringes (BD 309657) with a 27G needle (BD 305109). The entire solution was injected in less than 8 seconds. For all single vector tests, mice received plasmid delivery of 10 µg of the given PHAROS variant under a CMV promoter. For Sleeping Beauty-mediated integration, 20 µg of CMV-driven PHAROS in a donor vector was delivered alongside 10 µg of a Sleeping Beauty transposase plasmid (gift from Dhanasekaran Lab, Stanford University). For transient plasmid delivery, urine was collected 6 hours after plasmid injection unless otherwise stated. For Sleeping Beauty integration, urine was collected starting 24 hours after injection and every 2-3 days following for 21 days.

### Urine collection

For active urine collection, a hydrophobic plastic film was secured to a flat table. Mice were scruffed while on top of the plastic film to induce urination. Urine was then collected via micropipette and placed into a 1.5 mL tube and either processed immediately or stored at -80°C for later processing of numerous samples. Passive collection was performed for mice with tumor burden to reduce stress. An empty cage was coated with one package of hydrophobic LabSand (Braintree SKU: LABSAND), and mice were placed in the cage until a sufficient sample volume was collected.

### Serum collection

Blood was collected via saphenous vein puncture. Briefly, mice were restrained with their rear legs exposed. A single leg was shaved, and the saphenous vein was punctured using a 25G needle. Blood was collected using a Microvet 100µL clotting tube (Sarstedt, 20-1280-100). Samples were allowed to clot for at least 10 minutes and then centrifuged at 2000xg for 10 minutes to isolate serum. Serum samples were processed immediately.

### Luminescence assays

For NanoLuciferase assays, 5 µL of cell supernatant or 5 µL urine, unless otherwise stated, was taken for NanoLuciferase samples and diluted with 45 µL of 1x PBS in a white wall, flat-bottom 96-well plate. Substrate was prepared by diluting a 10 mM stock of fluorofurimazine 1:400 with a luminescence assay buffer consisting of 1 mM EDTA, 0.5% Tergitol NP-40, 0.05% Antifoam 204, 150 mM KCl, 100 mM MES, pH 6.0, 1 mM DTT, and 35 mM thiourea. 50 µL of substrate-buffer solution was added to each sample, and luminescence was read immediately on a Tecan Infinite M Plex microplate reader with a 1 s integration time.

For HiBiT samples, 100 µL of cell supernatant or 3 µL urine was added to a white wall, flat-bottom 96-well plate. Urine samples were diluted with 1x PBS to a total volume of 100 µL. Cell culture samples were mixed with 100 µL of the Nano-Glo HiBiT Extracellular Detection System reagents (including substrate and LgBiT protein) (Promega N2420). Dilute urine samples were processed similarly using Nano-Glo HiBiT Lytic Detection System (Promega N3030) due to its improved buffering capacity and lower baseline. After the addition of reagent, samples were incubated in the dark for 5 minutes to allow for HiBiT-LgBiT reconstitution, and luminescence was read on a Tecan Infinite M Plex microplate reader with a 1 s integration time.

### Smartphone Image collection

HEK293 cells were transiently transfected with 5 ng of CMV-Ph-SpT plasmid. 48 hours after transfection, cell culture supernatant was collected and serially diluted to create NanoLuc standards in duplicate in a white wall 96-well plate. Standards were imaged on a microplate reader as stated previously using the Nano-Glo HiBIT Lytic Detection system. Urine samples from mice receiving 10 ug HGD CMV-Ph-SpT via HGD were used for image quantification. 5 µL of urine was diluted and to 100 µL in 1x PBS and mixed 1:1 with the Nano-Glo HiBiT Lytic Detection reagent. The plate was placed inside a styrofoam container with a 7.5cm x 5cm hole cut in the lid, and a 10 second exposure image was taken on a iPhone 18 Pro in a dark room. Images were processed by extracting the average blue pixel intensity from a 50×50 pixel square at the center of the well using ImageJ software. Standard luminescence values were fit to a Pade (1,1) approximation and sample wells were interpolated.

### HiBiT buffer and biofluid measurements

For measurement of HiBiT standard curve in standard assay buffers, HiBiT Control protein (Promega N3010) was diluted to a concentration of 10 nM (10^-12^ moles per 100 uL) in each buffer. Serial 10-fold dilutions of each sample were conducted down to a lower concentration of 0.01 pM (10^-18^ mol in 100 µL). Sample luminescence was measured using the HiBiT Extracellular Detection kit as stated above.

For measuring the effect of dilution on a fixed concentration of HiBiT in a given biofluid, 500 µL samples of mouse plasma, serum, and urine were prepared at various dilutions ranging from 1x to 200x in 1x PBS -/-. 100 µL replicates were added to a white wall 96-well plate, and each sample was then treated with 0.5 µL of a 30 nM HiBiT control protein solution to minimize buffer dilution while adding fixed protein content to each sample. Samples were measured in triplicate using the HiBiT Extracellular Detection kit as stated above.

### PHAROS magnetic bead assay

For each sample to be measured, 12.5 µL of High Capacity Magne Streptavidin Beads (Promega, V7820) were placed into a 1.5 mL tube and placed on a magnetic rack (Sergi Lab Supplies 1005a). Storage buffer was removed, and beads were resuspended in 50 µL 1x TBS containing the corresponding recombinant biotinylated catcher protein, 5 µg per sample for SpyCatcher003 and 15 ug per sample of SnoopCatcher to account for slower binding kinetics. SpyCatcher003 and SnoopCatcher were produced with an N-terminal AviTag and His-tag for in situ biotinylation and purification by GeneScript. Beads were incubated with the catcher proteins for 30 minutes with rotation at slow speed to ensure bead suspension. Unbound catcher was removed by placing the tube onto the magnetic rack to isolate the liquid phase. The beads were washed three times with an equal volume of TBS before being resuspended in 25 µL of TBS per sample. Bead conjugations were prepared in bulk for each experiment to reduce variability in conjugation efficiencies between wells.

Corresponding volumes of urine or cell culture media were added to a MicroAmp TriFlex 96-Well PCR Reaction Plate (Thermo Scientific A43673) and diluted to a final volume of 125 µL with 1x TBS. For all experiments, 10 µL urine was used unless otherwise specified. 25 µL of conjugated bead suspension was then added to each well, mixing well between each addition to ensure proper bead suspension. Plates were sealed with an adhesive plate seal and incubated with rotation for 0.5 hours for SpyTag-only incubations and 2 hours for any assays containing SnoopTag, unless otherwise stated. PCR plates containing samples were then placed onto a 96-well ring magnet plate (Permagen S380) and supernatant removed. Each bead sample was washed with 150 µL of 1x TBS a total of three times, discarding washes.

Washed beads were then incubated with protease solution consisting of 5U of either TEV (NEB P8118S) or HRV 3C protease (Sigma SAE0045) in 25 µL of a buffer solution containing 50 mM Tris-HCl, 0.5 mM EDTA, and 1 mM DTT at pH 7.5. The beads were carefully resuspended by pipetting, and the plate was resealed and incubated with rotation for 30 minutes, unless otherwise specified. Following incubation, the plate was put onto a 96-well ring magnet plate and 25 µL of 1x TBS was added to each sample for a final volume of 50 µL. The entire supernatant fraction was collected by aspirating off the beads while on the magnet and placed into a white-wall 96-well plate. Each sample was mixed with 50 µL of NanoLuciferase buffer and substrate, as described above. Luminescence was then measured on a Tecan Infinite M Plex microplate reader with a 1 s integration time.

### FLAG and SpyTag comparison pulldown

For each sample, 250 µL of cell culture media containing FLAG and SpyTag003 fused HiBiT was mixed with Protein G Dynabeads (Thermo Scientific 10003D) conjugated with 5 ug of either anti-FLAG M2 Ab (Sigma F3165) or SpyCatcher003-hIgG1Fc (Bio-Rad TZC009) in a 1.5 mL tube. Mixtures were incubated for 1 hour at room temperature with rotation. Unbound protein was washed with an equal volume (250 µL) 1x PBS for a total of three washes. To elute the entire antibody-protein complex, beads were eluted with 3 washes of 30 µL of 50 mM acidic glycine buffer (pH 2.8). Elution fractions were combined and immediately neutralized with a 10 µL addition of 1.0 M Tris buffer (pH 8). The entire sample luminescence was measured using HiBiT Extracellular Detection kit as stated above.

### mRNA synthesis via in vitro transcription

Genes encoding PHAROS were cloned into a plasmid template flanked by optimal 5’ and 3’ UTRs containing a T7 promoter, which was a gift from Prof. Michael Elowitz. The 5’ and 3’ UTRs were taken from the human alpha-globulin RNA with an optimized Kozak sequence, and the amino-terminal enhancer of split mRNA and mitochondrial encoded 12S ribosomal RNA, respectively ^54^. A poly-A-tail was added to the DNA template via PCR using the Phanta UniFi PCR master mix (Vazyme, P516) and a reverse primer containing a 200 bp polyA sequence synthesized by IDT. Following amplification, the PCR products were cleaned and concentrated using the DNA Clean & Concentrator kit (Zymo Research, catalog# D4033). *In vitro* transcription mRNA and co-translational capping from the DNA template were performed using CleanCap® AG 3’ OMe CleanScript™ IVT Kit (TriLink, K-7413) with 100% N1-methyl-pseudouridine-5’-triphosphate modified base replacement and supplemented with a murine RNase inhibitor (NEB, M0314). The synthesized mRNA was purified using the Monarch RNA Cleanup kit (NEB, T2050) and eluted in nuclease-free water and the concentration was measured using a Thermo Scientific NanoDrop. The synthesized mRNA was stored at -80°C until used for mRNA transfections or LNP formulation.

### mRNA transfection in Huh7 cells

Huh7 cells were cultured in 96-well tissue-culture treated plated under standard culture conditions. At 90-100% confluency, cells were transiently transfected with mRNA using Lipofectamine MessengerMAX transfection reagent (Thermo Scientific LMRNA001) per manufacturer’s protocol.

### mRNA lipid nanoparticle formulations

mRNA was diluted in 50 mM citrate buffer, pH 3.5 as the aqueous phase for an N:P ratio of 6. Lipids were prepared by dissolving D-Lin-MC3-DMA (MedChemExpress, HY-112251), DSPC (Avanti Polar Lipids, A80365), Cholesterol (Avanti Polar Lipids, A80000), and DMG-PEG2000 (Avanti Polar Lipids, A80151) at 50:10:38.5:1.5 molar ratios and a total concentration of 12.5 mM in ethanol. The aqueous and lipid mixtures were mixed at a 3:1 ratio at a flowrate of 3 mL/min on a PreciGenome NanoGenerator Flex-M. The formulation was diluted 1:30 in PBS -/- (Gibco 10010-023) to reduce the ethanol concentration and then concentrated in Amicon Ultra centrifugal units with a 10 kDa MWCO (Sigma, UFC9010). Encapsulation efficiency was measured using the QuantiFluor RNA system in duplicate (Promega, E3310) according to the manufacturer’s protocols. 2 wells of each LNP were lysed using 2% TritonX in TE buffer to measure total RNA quantity and compared to intact samples. Initial samples were also validated for particle size and polydispersity via dynamic light scattering on a Wyatt Dynapro II plate reader.

### mRNA-LNP delivery

For systemic delivery of mRNA-LNPs, the dose of mRNA was determined by the encapsulation efficiency and diluted to a concentration of 50 µg/mL in 1x PBS. Female BALB/c mice were injected i.v. with a total volume of 200 µL for a dose of 10 µg (∼0.5 mg/kg) of RNA unless otherwise stated. Urine samples were collected 4 hours after injection, and luminescence quantified as previously described.

For delivery to the lung, RNA-LNPs stored at -80°C in 12% sucrose buffer were diluted in PBS sucrose to a concentration of 200 µg/mL and 5% sucrose. 10 µg of mRNA-LNPs (∼0.5 mg/kg) were delivered via intratracheal instillation (i.t.) in a volume of 50 uL. Briefly, mice were anesthetized with isoflurane and placed on an intubation stand. The mouse’s mandible was lifted, and the vocal cord was visualized with a speculum. An intubation tube (1 inch 20G disposable catheter) was inserted into the trachea with a guide wire (Mouse Intubation Pack, Hallowell EMC). After removing the guide wire, the LNP suspension was instilled into the lung during natural breathing. Urine samples were collected 4 hours following delivery and luminescence was measured using the Nano-Glo HiBiT Lytic Detection Kit on a BioTek Cytation C10 Confocal Imaging Reader with a gain of 150.

### Tissue isolation and luciferase quantification

Mice were euthanized via CO2 and transcardially perfused with cold PBS (without Mg^2+^ or Ca^2+^), first through the right ventricle then the left to ensure full perfusion of both lung and liver tissue. Both lungs and one liver lobe were dissected and placed into 2 mL of 1x PBS in a 6-well plate to remove any residual fluid following perfusion. Tissues were then placed in 0.5 mL of 1x PBS for 30 minutes to allow for protein secretion into the surrounding supernatant. 100 µL of PBS was removed containing secreted luciferase protein and placed in a white-wall 96-well plate. Luminescence was again measured using the Nano-Glo HiBiT Lytic Detection Kit on a BioTek Cytation C10 Confocal Imaging Reader with a gain of 150.

### Stereotaxic injections

Stereotaxic injections were performed as previously described ^55^. Briefly, viruses were delivered into brains of female BALB/c mice at 8-12 weeks of age using a Kopf stereotaxic alignment system (model 1900). Viruses were injected into the mPOA bilaterally (±0.65 mm ML, +0.2 mm AP, and -0.53 mm Z). Viruses were infused at a rate of 200 nL/min using a syringe pump (Harvard Apparatus), and the needle was left for an additional 5 min and withdrawn at 1 min/mm.

Metastatic colorectal mouse model

Mice were implanted with HCT116 cells, as previously described^51^. Briefly, Firefly luciferase-expressing HCT116 cells were harvested with trypsin-EDTA solution and washed in serum-free McCoy 5a media at a concentration of 2×10^5^ cell/mL. NSG mice (Jackson Lab #005557) age 7-9 weeks underwent intrasplenic injection of 10^4^ cells (50 µL) followed by splenectomy. Tumors were allowed to form for 14 days, at which point bioluminescent imaging to monitor tumor formation was performed. At day 14, 5×10^11^ vg of AP-1 sensing PHAROS cassette AAVs were administered via tail vein injection in 200 µL for both control and HCT116 cohorts. Urine samples were collected and bioluminescent imaging were conducted on days 21 and 28, and urine samples were processed immediately following collection. Following urine collection on day 28, mice were euthanized via CO2, following which liver tissue was dissected and liver and body weight were collected.

### *In vivo* imaging and analysis

To measure Firefly luciferase of mice receiving intrasplenic injection of FLuc-expressing HCT116 cells, mice were injected i.p. with 3 mg D-luciferin (GoldBio, eLUCK1g) solubilized in sterile filtered 0.9% saline solution. After 10 minutes, mice were anesthetized with isoflurane, and a broadband luminescent reading was taken with an exposure time of 5s on a Xenogen IVIS Spectrum. Images were processed using AuraAnalysis by Spectra Instruments Imaging.

### Statistical analysis

For *in vitro* experiments, values are reported as the average of three biological replicates and representative of at least two independent biological experiments, unless otherwise specified. For experiments comparing two groups, a Student’s t-test was used to determine statistical significance, following confirmation that equal variance could be assumed (F-test). If equal variance could not be assumed, then a Welch’s correction was used. If the data were not normally distributed, a Mann-Whitney *U* test was used to test for significance. For experiments with more than two groups, a one-way ANOVA with a post hoc Tukey’s correction was used for multiple comparisons among the different means, and Sidak’s test was used for specific comparisons. For experiments tracking cohorts over time or with multiple conditions, a 2-way ANOVA with a post hoc Tukey’s correction was used, or Sidak’s test for specific comparisons. Data was considered statistically significant when the p-value was less than 0.05. Data is presented as average +/- SEM, unless otherwise stated. All statistical analysis was performed using Prism 10.2.2 (GraphPad).

