## Supplemental Materials for "Multiplexable synthetic urinary biomarkers for in vivo intracellular monitoring"

### Supplementary Information

This document contains the following supplementary figures and table for the provided manuscript:


**Supplementary Figure 1**: Screening for direct HiBiT peptide secretion *in vitro*

**Supplementary Figure 2:** Amino acid sequences for *in vivo* PHAROS designs

**Supplementary Figure 3:** HiBiT standard control for various buffers and biofluids

**Supplementary Figure 4:** FLAG immunoprecipitation compared to SpyCatcher covalent pulldown for optimal protein recovery

**Supplementary Fig 5:** Initial PHAROS design pulldown efficiency from blood and urine

**Supplementary Figure 6:** Negligible toxicity of long-term expression of PHAROS

**Supplementary Figure 7:** Sample LNP formulation validation

**Supplementary Figure 8:** Optimization of proteolytic elution for PHAROS multiplexing

**Supplementary Figure 9:** *In vitro* validation of multiplexed miR-122 regulated mRNA screening in liver cells

**Supplementary Figure 10:** *In vitro* screening of mutant KRAS-responsive genetic reporters

**Supplementary Figure 11:** Imaging NSG mice for tumor burden tracking

**Supplementary Figure 12:** ROC analysis of PHAROS for cancer classification

**Supplementary Table 1:** KRAS-responsive gene enhancer sequences

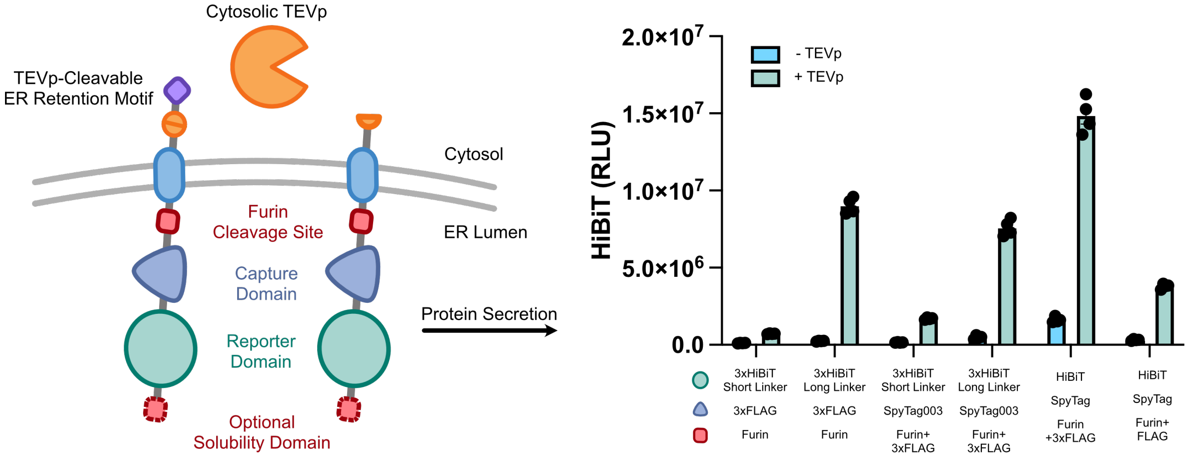


**Supplementary Figure 1: Screening for direct HiBiT peptide secretion *in vitro***

Overview of protease-gated assay design based on Retained Endoplasmic Cleavage Secretion (RELEASE) platform [26] to identify HiBiT peptide architectures compatible with the canonical secretion pathway, screened in HEK293 cells. Designs were fused to a RELEASE architecture consisting of a type-I transmembrane domain, tobacco etch virus protease (TEVp) cleavage site, and a di-arginine endoplasmic reticulum (ER) retention domain. This ER retention domain inhibits protein secretion unless co-delivered with TEVp, providing information on how well HiBiT designs can be stably expressed under post-transcriptional control (retained) and constitutively secreted (with TEVp). Three HiBiT copies linked with short (4-residue) or long (10-residue) linkers were used as a reporter domain with only FLAG (DYKDDDDK), 3xFLAG (DYKDHDGDYKDHDIDYKDDDDK), or SpyTag003 as a capture domain. Designs were fused to RELEASE architecture via furin-cleavable linker that also served as a solubility domain in all designs. In SpyTag003 designs, 3xFLAG or FLAG were included as additional solubility domains. Additional 1xHiBiT-SpyTag003 designs were screened with 2 copies of scrambled HiBiT between the furin cleavage site and transmembrane domain, as well as a N-terminal FLAG tag solubility domain to test versions with smaller secreted outputs while controlling for total protein length. 3xFLAG-3xHiBiT-LongLinker and FLAG-HiBiT-SpyTag003 designs were carried forward as larger and smaller peptide products that provided robust protein retention and strong expression upon induction indicating various regulation capabilities of these designs.

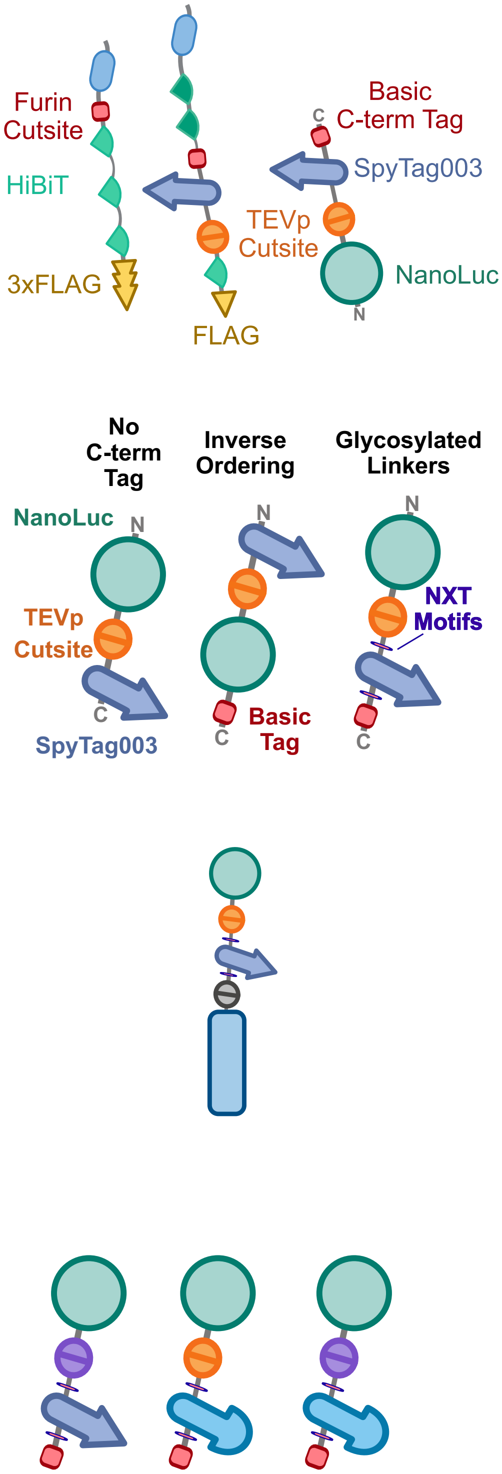


**3xFLAG-3xHiBiT-FurinCS-B7H6-TMD**
DYKDHDGDYKDHDIDYKDDDDKGSGSVSGWRLFKKISGSGSGSGSGS
VSGWRLFKKISGSGSGSGSGSVSGWRLFKKISGSSGRSKRSVIDGFTLTS
IHWWPISFIGVGLVLLIVLIPWKKICNKSGGGSLENLYFQ

**FLAG-HiBiT-tevCS-SpyTag003-FurinCS-2xcpHiBiT-B7H6-TMD**
DYKDDDDKGSVSGWRLFKKISGSSLENLYFQSGSGSRGVPHIVMV
DAYKRYKGSSGRSKRSVIDGFTLTSGSGSFKKISVSGWRLGSGS
FKKISVSGWRLIHWWPISFIGVGLVLLIVLIPWKKICNKSSGGGSLENLYFQS

**secNLuc-tevCS-SpyTag003-FurinScar**
VFTLEDFVGDWRQTAGYNLDQVLEQGGVSSLFQNLGVSVTPIQRIVLSGEN
GLKIDIHVIIPYEGLSGDQMGQIEKIFKVVYPVDDHHFKVILHYGTLVIDGVTP
NMIDYFGRPYEGIAVFDGKKITVTGTLWNGNKIIDERLINPDGSLLFRVTING
VTGWRLCERILAGSGENLYFQSGGSRGVPHIVMVDAYKRYKSGRSKR

**secNLuc-tevCS-SpyTag003 (No C-term Tag)**
VFTLEDFVGDWRQTAGYNLDQVLEQGGVSSLFQNLGVSVTPIQRIVLSGEN
GLKIDIHVIIPYEGLSGDQMGQIEKIFKVVYPVDDHHFKVILHYGTLVIDGVTP
NMIDYFGRPYEGIAVFDGKKITVTGTLWNGNKIIDERLINPDGSLLFRVTING
VTGWRLCERILAGSGENLYFQSGGSRGVPHIVMVDAYKRYK

**SpyTag003-tevCS-secNLuc-FurinScar (Inverse Ordering)**
RGVPHIVMVDAYKRYKGSGENLYFQSGGSVFTLEDFVGDWRQTAGYNLD
QVLEQGGVSSLFQNLGVSVTPIQRIVLSGENGLKIDIHVIIPYEGLSGDQMG
QIEKIFKVVYPVDDHHFKVILHYGTLVIDGVTPNMIDYFGRPYEGIAVFDGKK
ITVTGTLWNGNKIIDERLINPDGSLLFRVTINGVTGWRLCERILAGSSGRSKR

**secNLuc-tevCS-NXT-SpyTag003-NXT-FurinScar (Glyco Linkers, Ph-SpT)**
VFTLEDFVGDWRQTAGYNLDQVLEQGGVSSLFQNLGVSVTPIQRIVLSGEN
GLKIDIHVIIPYEGLSGDQMGQIEKIFKVVYPVDDHHFKVILHYGTLVIDGVTP
NMIDYFGRPYEGIAVFDGKKITVTGTLWNGNKIIDERLINPDGSLLFRVTING
VTGWRLCERILAGSGENLYFQSGSNGTGSRGVPHIVMVDAYKRYKGSNVT
GSSGRSKR

**secNLuc-tevCS-NXT-SpyTag003-NXT-CathLCS-mIgG1Fc (Brain-2-Urine)**
VFTLEDFVGDWRQTAGYNLDQVLEQGGVSSLFQNLGVSVTPIQRIVLSGEN
GLKIDIHVIIPYEGLSGDQMGQIEKIFKVVYPVDDHHFKVILHYGTLVIDGVTP
NMIDYFGRPYEGIAVFDGKKITVTGTLWNGNKIIDERLINPDGSLLFRVTING
VTGWRLCERILAGSGENLYFQSGSNGTGSRGVPHIVMVDAYKRYKGSNVT
GSHRFRGHSVPEVSSVFIFPPKPKDVLTITLTPKVTCVVVDISKDDPEVQFS
WFVDDVEVHTAQTQPREEQFNSTFRSVSELPIMHQDWLNGKEFKCRVNSA
AFPAPIEKTISKTKGRPKAPQVYTIPPPKEQMAKDKVSLTCMITDFFPEDITV
EWQWNGQPAENYKNTQPIMDTDGSYFVYSKLNVQKSNWEAGNTFTCSVL
HEGLHNHHTEKSLSHSPGK

**secNLuc-hrvCS-NXT-SpyTag003-NXT-FurinScar (Ph-SpH)**
VFTLEDFVGDWRQTAGYNLDQVLEQGGVSSLFQNLGVSVTPIQRIVLSGEN
GLKIDIHVIIPYEGLSGDQMGQIEKIFKVVYPVDDHHFKVILHYGTLVIDGVTP
NMIDYFGRPYEGIAVFDGKKITVTGTLWNGNKIIDERLINPDGSLLFRVTING
VTGWRLCERILAGSGLEVLFQGPGSNGTGSRGVPHIVMVDAYKRYKGSNVT
GSSGRSKR

**secNLuc-tevCS-NXT-SnoopTagV2-NXT-FurinScar (Ph-SnT)**
VFTLEDFVGDWRQTAGYNLDQVLEQGGVSSLFQNLGVSVTPIQRIVLSGEN
GLKIDIHVIIPYEGLSGDQMGQIEKIFKVVYPVDDHHFKVILHYGTLVIDGVTP
NMIDYFGRPYEGIAVFDGKKITVTGTLWNGNKIIDERLINPDGSLLFRVTING
VTGWRLCERILAGSGENLYFQSGSNGTGSKLGYIEFYKVEKGSNVT
GSSGRSKR

**secNLuc-hrvCS-NXT-SnoopTagV2-NXT-FurinScar (Ph-SnH)**
VFTLEDFVGDWRQTAGYNLDQVLEQGGVSSLFQNLGVSVTPIQRIVLSGEN
GLKIDIHVIIPYEGLSGDQMGQIEKIFKVVYPVDDHHFKVILHYGTLVIDGVTP
NMIDYFGRPYEGIAVFDGKKITVTGTLWNGNKIIDERLINPDGSLLFRVTING
VTGWRLCERILAGSGLEVLFQGPGSNGTGSKLGYIEFYKVEKGSNVT
GSSGRSKR

**Supplementary Figure 2: Amino acid sequences for *in vivo* PHAROS designs**

Amino acid sequences of preliminary PHAROS designs tested *in vivo* and used in Fig. 1C, 1G-F, 2E-F, and 3C. Short GS linkers were used to fuse domains in all designs, and signal peptides not shown. HiBiT designs used CD8a signal peptide while NanoLuc designs used IL6 signal peptide to direct proteins for secretion. Nonfunctional/scrambled HiBiT copies were created by circularly permuting the 11-amino-acid sequence. The B7-H6 transmembrane domain plus 8 juxtamembrane residues was used in all HiBiT designs given its high protein secretion output and compatibility with ER retention assays[56]. NXT motifs were chosen by screening designs with a bioinformatic N-glycosylation predictor, NetNGlyc-1.0[57].

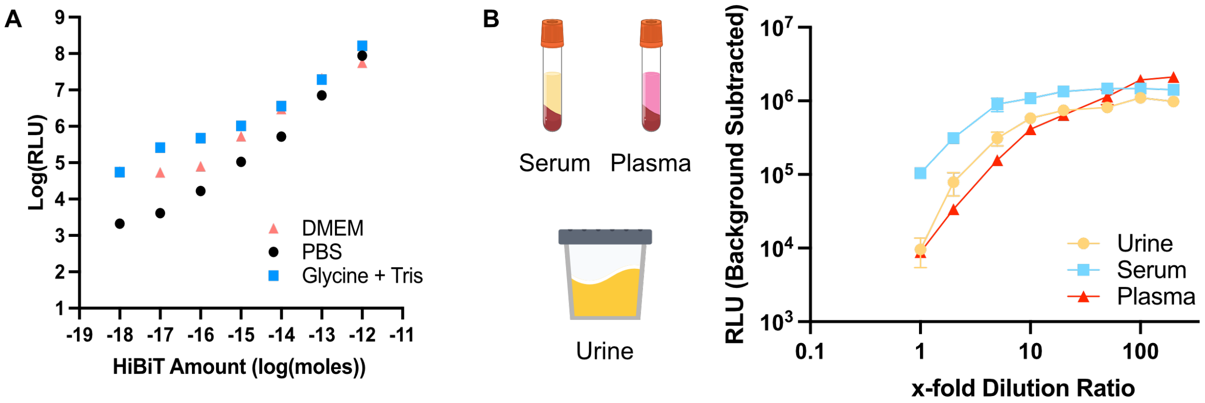



**Supplementary Figure 3: HiBiT standard control for various buffers and biofluids**

(**A**) HiBiT control peptide standard diluted to various conditions in common buffers, including DMEM (cell supernatant), PBS (assay standard), and Glycine + Tris (elution buffer) demonstrating dynamic range and effect of buffer changes on luminescent signal. PBS provides the best dynamic range via extending resolution at low HiBiT concentrations. (**B**) Fixed $1.5 \times 10^{-14}$ moles of HiBiT control in 0.5 µL PBS diluted into various biofluids for potential collection to identify best assay dilution regime for *in vivo* samples. Urine, plasma, and serum were diluted to the proper ratio with PBS prior to adding in fixed HiBiT quantity. Each point represents a 100 µL sample tested in triplicate, and error bars show ± SEM.

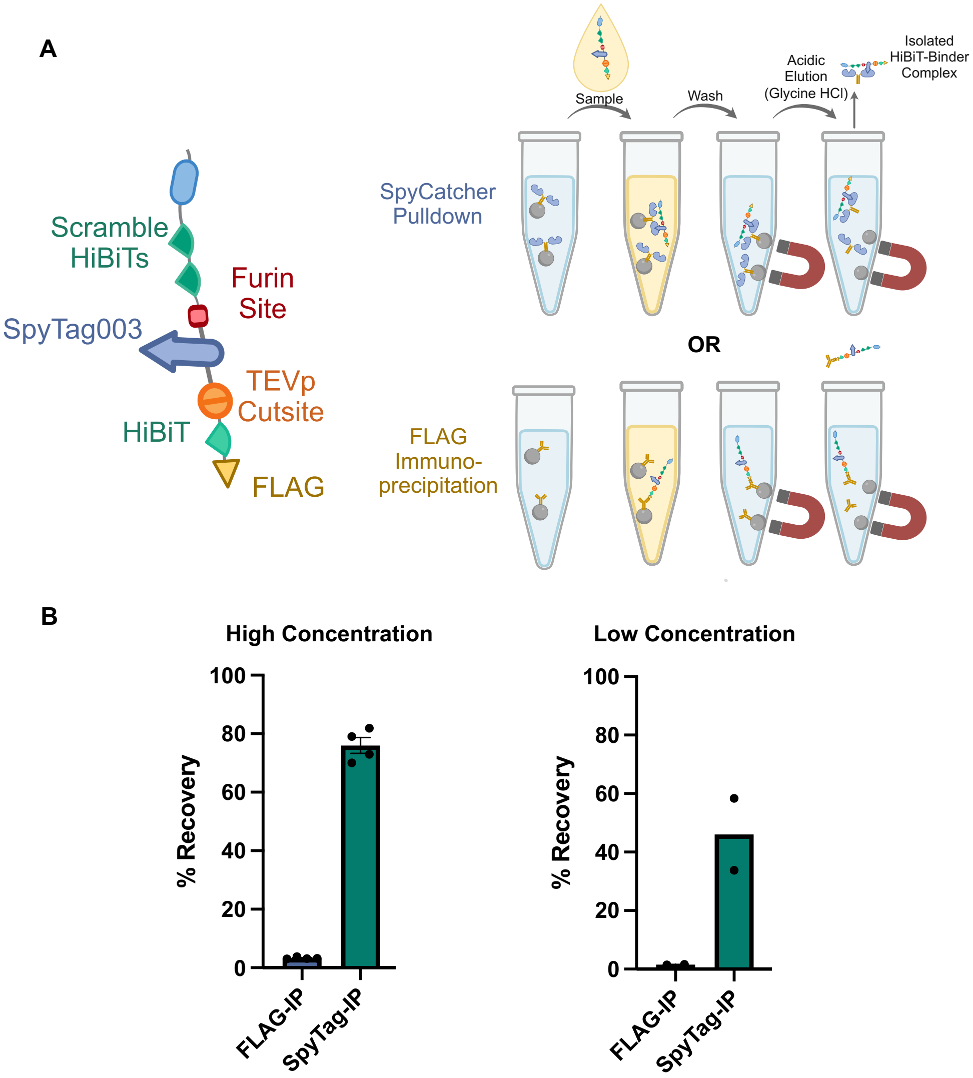


**Supplementary Figure 4: FLAG immunoprecipitation compared to SpyCatcher covalent pulldown for optimal protein recovery**

(**A**) Schematic showing FLAG-1xHiBiT-SpyTag003 based design used to compare HiBiT recovery via FLAG immunoprecipitation purification versus SpyTag003 isopeptide bond-mediated pulldown. Cell culture samples were processed either directly from cells (high concentration) or diluted to roughly 25,00 RLU in mouse urine diluted 10-fold in PBS to test overall pulldown efficiency and pulldown efficiency in low-concentration, urine-based buffers as expected from *in vivo* samples. To ensure consistency, FLAG M2 antibody (Sigma) and a SpyCatcher003-Fc fusion (Bio-Rad) were conjugated to protein G Dynabeads (Thermo Scientific), and binding complexes were eluted via acidic glycine buffer neutralized in Tris buffer (see Materials and Methods). (**B**) Cell culture samples show that at a high concentration regime, SpyCatcher003 pulldown improves recovery to 76% from 3.3% using FLAG antibodies. At low concentrations, FLAG antibody recovery is at the limit of detection (1.5%) while SpyCatcher003 recovery improves to between 30% and 60%. Each point represents one pulldown assay run, and error bars shown represent ± SEM.

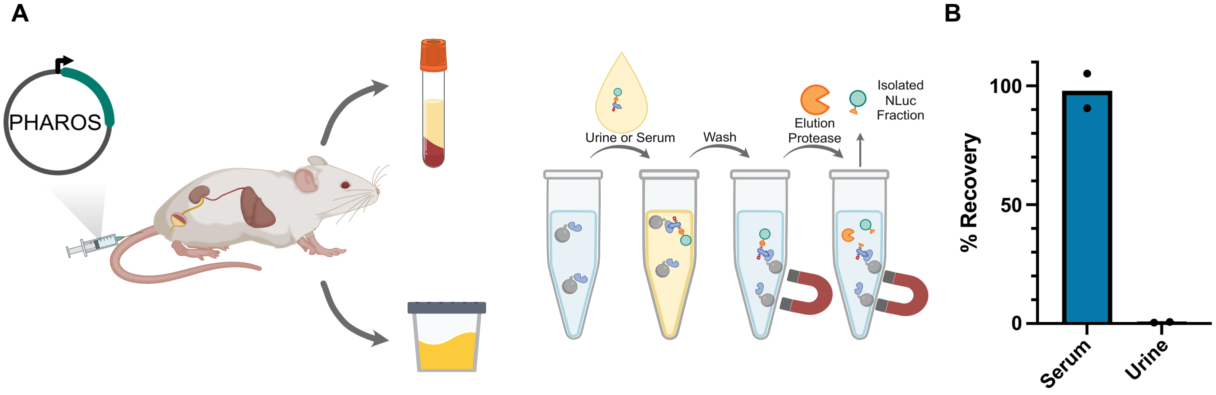


**Supplementary Fig 5: Initial PHAROS design pulldown efficiency from blood and urine**
(**A**) Schematic of PHAROS plasmid encoding NanoLuc-tev-SpyTag003-FurinScar variant delivered to mice at 10 µg pDNA dose via HGD. Blood and urine were collected and 3 µL of each fluid was screened using pulldown style assay (see Materials and Methods). (**B**) Total NanoLuc signal recovery after pulldown calculated relative to 3 µL urine sample control shown. Each dot represents blood or urine from one mouse. The same mice were used for both blood and urine collection.

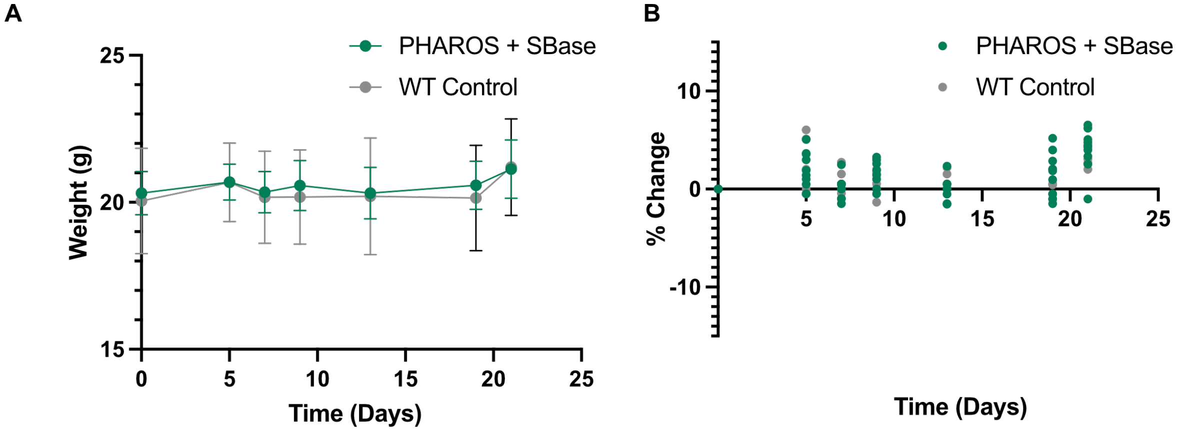


**Supplementary Figure 6: Negligible toxicity of long-term expression of PHAROS**

(**A**) Weight of mice treated with PHAROS + SBase ($n = 10$) or WT control ($n = 4$). Total body weight shown; each point represents the average of total cohort, and error bars represent ± SD. No significant difference was found between the two cohorts using a mixed-model 2-way ANOVA ($p = 0.6798$). (**B**) Percent body weight change of each mouse following injection. Each point represents one mouse at every time point sampled.

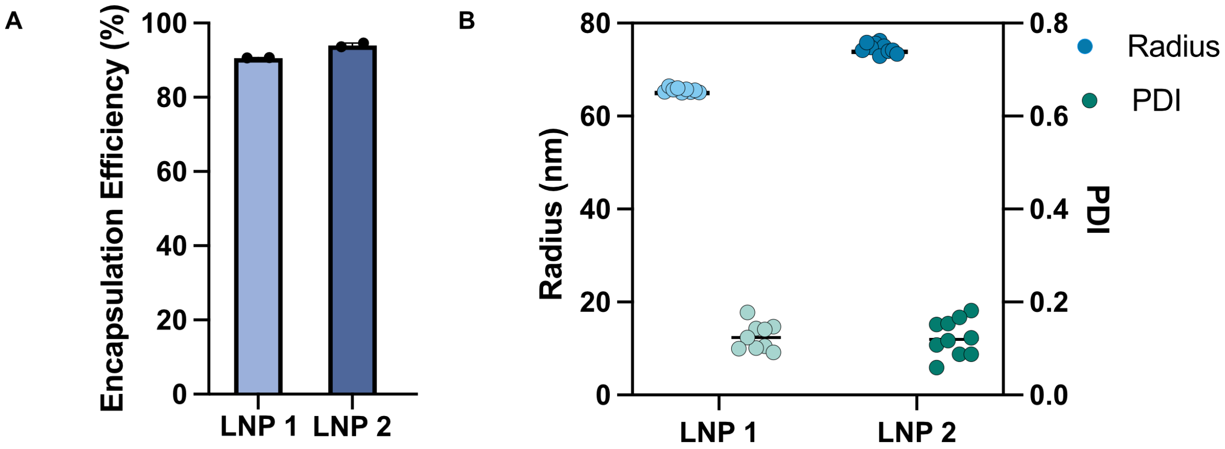


**Supplementary Figure 7: Sample LNP formulation validation**
(**A**) Encapsulation efficiency of two LNP formulations at N:P = 6 measured using QuantiFluor RNA assay, comparing free RNA concentration in 1 µL intact LNP to that of 1 µL LNP lysed in 2% TritonX. Percent encapsulation calculated as 100%x(1- (Intact / Lysed)). (**B**) Particle sizes of two LNP formulations measured via dynamic light scattering. Radius and polydispersity index (PDI) are shown. Each point represents one acquisition taken in a single run.

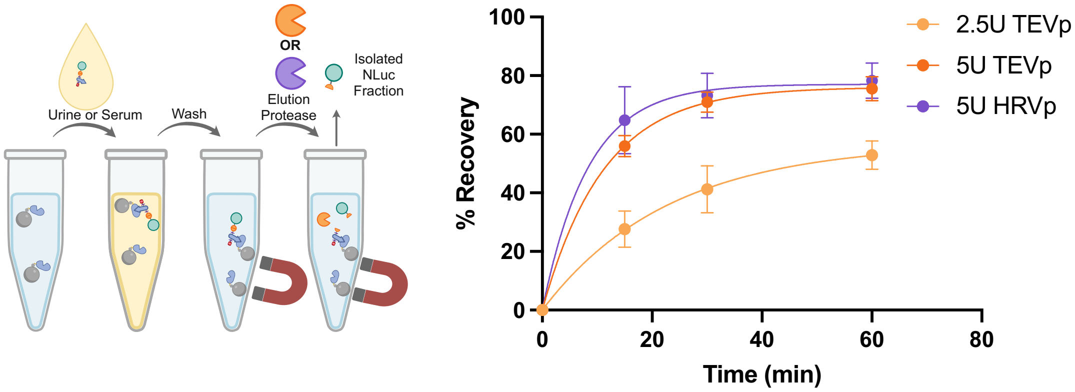



**Supplementary Figure 8: Optimization of proteolytic elution for PHAROS multiplexing**
Schematic of pulldown-style protocol leveraging orthogonal viral proteases for NanoLuc elution from bead-Catcher complexes (left). Dose and time course of TEVp and HRVp elution to identify optimal dose and incubation at room temperature from *in vitro* transfected cell culture supernatant. Protease and bead complexes incubated in 25 µL protease elution buffer (right). Optimal elution conditions for both proteases found to be 30-minute incubation with 5U protease.

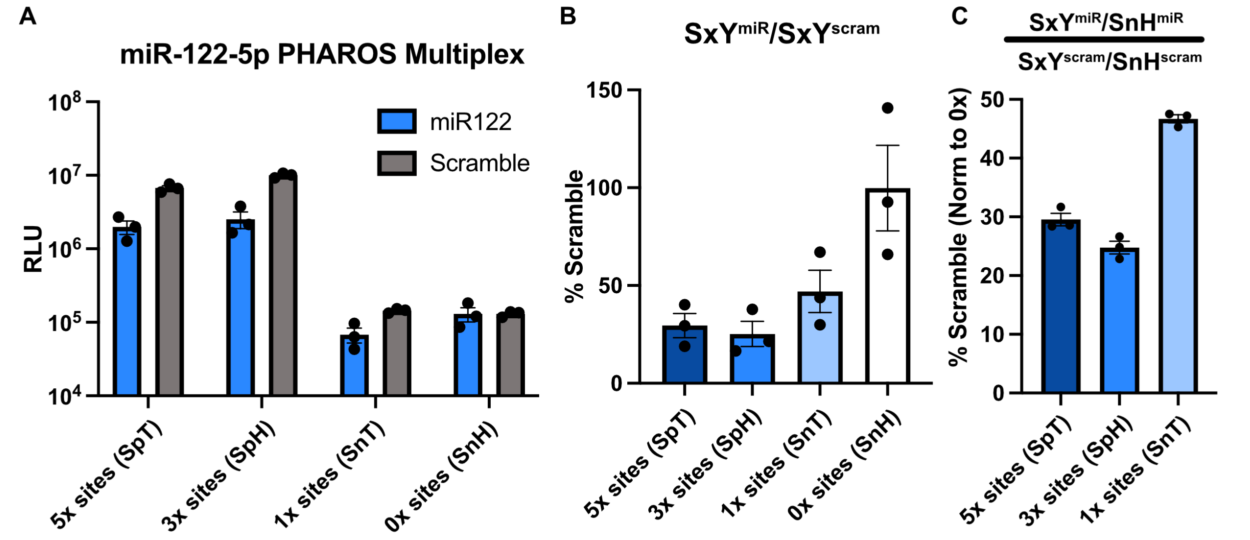



**Supplementary Figure 9: *In vitro* validation of multiplexed miR-122 regulated mRNA screening in liver cells**

(**A**) Luminescence of Huh7 cells co-transfected with 100 ng of each PHAROS variant with either 5x (SpT), 3x (SpH), 1x (SnT), or 0x (SnH) binding sites for miR-122-5p or its scramble. miR-122 site containing variants (blue) consistently show a decrease in overall signal relative to scrambled control (grey). Each point represents one 5 µL media sample from a single well of a 96-well plate processed independently with its corresponding catcher-protease pair, and each well was processed with all assay conditions. (**B**) Processing of luminescence data to show miR-122 site-containing variants normalized to the average of the scrambled control for each PHAROS variant. (**C**) Further normalization of each sample by the corresponding 0x-condition sample from its same well to normalize delivery variability.

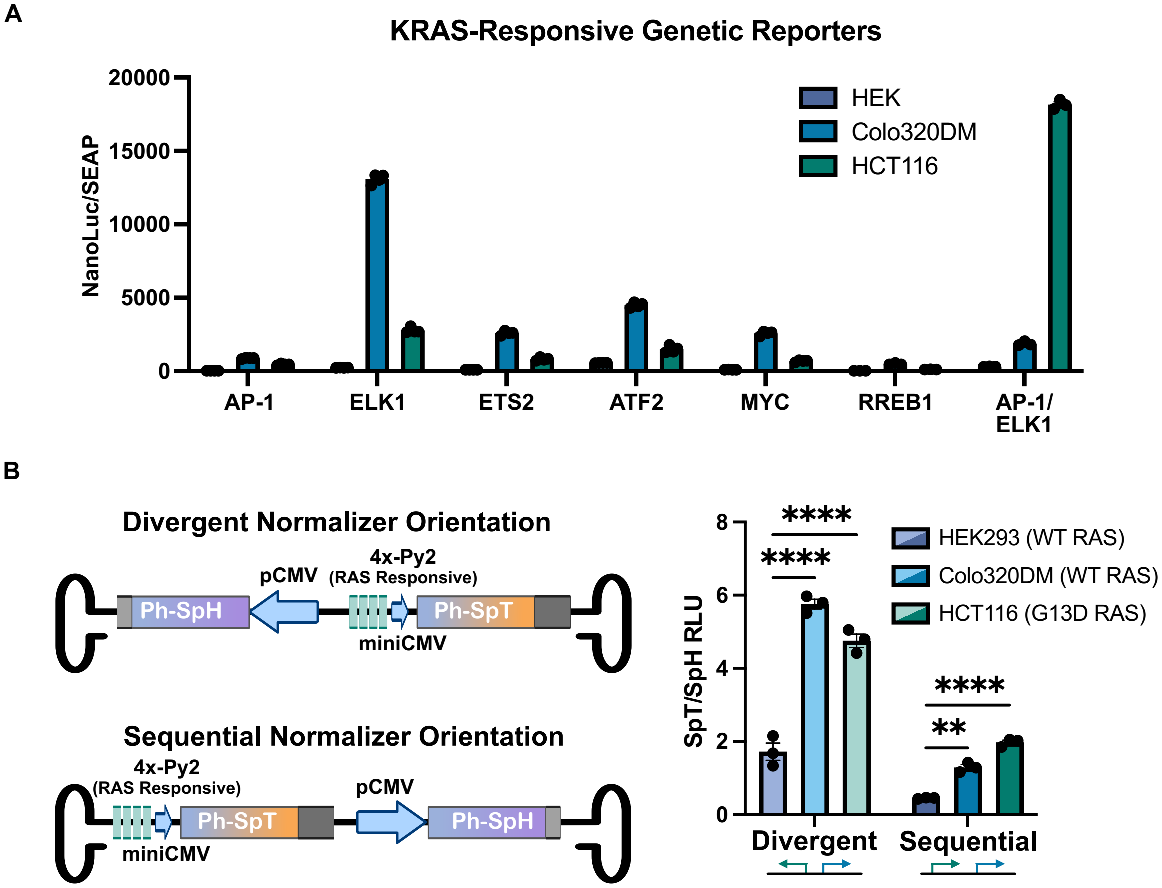


**Supplementary Figure 10: *In vitro* screening of mutant KRAS-responsive genetic reporters**
Luminescence of KRAS oncogene reporters transfected in HEK293 (WT KRAS, noncancerous), Colo320DM (WT KRAS, colorectal carcinoma), and HCT116 (G12D KRAS, colorectal carcinoma) to identify enhancer-based genetic reporters to identify KRAS-driven dysregulation via the MAPK-ERK pathway exclusively. NanoLuc/PHAROS values are normalized to secreted embryonic alkaline phosphatase (SEAP) as a co-secretion marker to account for transfection variability between cell lines. (**B**) Cell culture validation of AP-1/KRAS sensing cassette in two gene orientations via transfection into HEK293 (WT KRAS), Colo320DM (WT KRAS), and HCT116 (KRAS G12D) transfecting 20 ng, $p = <0.0001$ (Divergent HEK vs Colo320DM and Divergent HEK vs HCT116), $p = 0.0033$ (Sequential HEK vs Colo320DM), and $p < 0.0001$ (Sequential HEK vs HCT116) by 2-way ANOVA with Sidak test. ** $p < 0.01$. **** $p < 0.0001$.

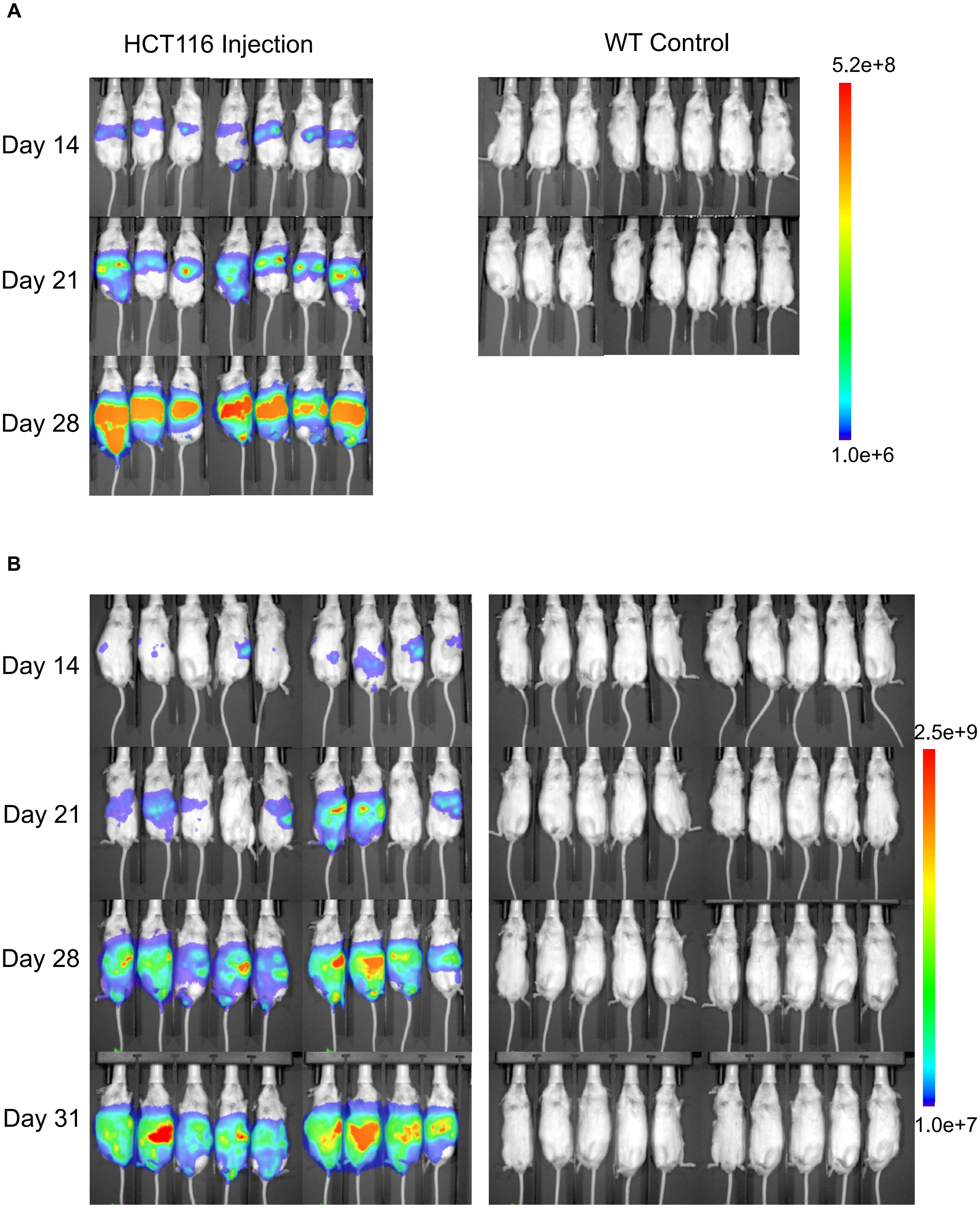


**Supplementary Figure 11: Imaging NSG mice for tumor burden tracking**
(**A**) Bioluminescent images (BLI) of all male NSG mice at 14 days, 21 days, and 28 days following HCT116 injection showing predominantly liver-focused metastasis. Each mouse received a 3 mg d-luciferin injection i.p. and was imaged with a 5 s exposure following a 10-minute incubation. BLI images of control mice not taken at Day 28. (**B**) Bioluminescent imaging for all mice at 14

days, 21 days, 28 days, and 31 days following HCT116 injections showing variable tumor growth and widespread metastasis. Each mouse received a 3 mg d-luciferin injection i.p. and was imaged with a 1 s exposure following a 10-minute incubation.

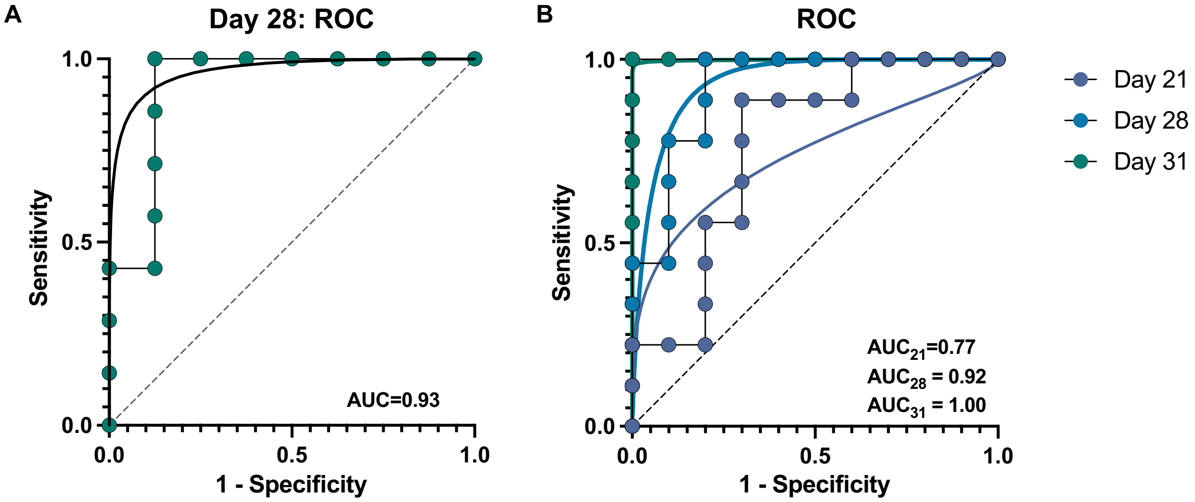


**Supplementary Figure 12: ROC analysis of PHAROS for cancer classification**
(**A**) ROC analysis of Day 28 diagnostic performance between WT and Tumor groups for HCT116 metastatic tumor model. (**B**) ROC analysis of HCT116 injection model cohort with widespread metastasis for each day measurement. Discretized data shown as dots, with theoretical ROC curve drawn for Gaussian distributions of the given cohorts fit by maximum likelihood estimation.

**Supplementary Table 1: KRAS-responsive gene enhancer sequences**

Key MAPK-ERK responsive transcription factors and cognate enhancer sequences used for KRAS-specific genetic reporters. Enhancers for AP-1[58], Elk-1/SR[59], ETS2[60,61], ATF2, Myc[63], RREB1[64], and AP-1/Elk-1[50] were identified and placed in tandem upstream of a miniCMV promoter to induce robust PHAROS secretion in the presence of KRAS hyperactivity. AP-1: Activator protein 1. Elk-1: ETS-like protein 1. SRF: Serum response factor. ATF2: Activating transcription factor 2. RREB1: Ras-responsive element binding protein 1. SRE: Serum response element. EBS: ETS binding site. RRE: Ras-responsive element. Py2: Polyoma virus enhancer.

| Gene | Enhancer Repeat | Sequence |
| --- | --- | --- |
| AP-1 | 4x-E2 | CTAGAAGTTTGTTGACTCATTAGA |
| Elk-1-SRF | 4x-SRE | GGATGTCCATATTAGGACATC |
| Ets2/Elk-1 | 5x-EBS | ACCGGAAGT |
| ATF2 | 6x-ATF2 | GTGACGTCA |
| Myc | 5x-Ebox | CACGTG |
| RREB1 | 5x-RRE | CCCCAAACCACCCC |
| AP-1/Elk-1 | 4x-Py2 | CAGGAAGTGACTAAC |
